# ZEB1-mediated epigenetic priming establishes cellular pliancy in the human mammary epithelium

**DOI:** 10.64898/2026.12.19.775420

**Authors:** Rahma Benhassoun, Christelle Lamblot, Roxane M. Pommier, Laurie Tonon, Frédérique Fauvet, Rochelle L. Tiedemann, Rita Khoueiry, Francesca Angileri, Victoria Jacquot, Hadrien de Blander, Anthony Ferrari, Thomas Walter, Benjamin Gibert, Austin Y. Shull, Anne-Pierre Morel, Alain Puisieux, Maria Ouzounova

## Abstract

Tumor initiation is generally attributed to the progressive acquisition of oncogenic mutations, yet identical lesions produce markedly different outcomes depending on the cell in which they arise, establishing the cell-of-origin as a central determinant of cancer susceptibility. However, much remains unclear regarding why some normal cells accommodate oncogenic stress while others fail, in part because cellular responses have largely been examined after oncogene activation, leaving unresolved whether transformation competence is induced by oncogenic signaling or reflects properties already present within specific cellular states. To address this question, we performed single-cell multiomic profiling of mammoplasty-derived human mammary organoids under inducible oncogenic RAS activation and observed that organoids preserve the transcriptional and chromatin heterogeneity of the native epithelium. Upon oncogenic RAS activation, epithelial populations diverged markedly: some disappeared, whereas others persisted, expanded, or acquired epithelial-to-mesenchymal transition (EMT)-associated features. Notably, pre-existing chromatin accessibility profiles distinguish epithelial populations with different responses to RAS, with the responsive and non-responsive luminal progenitor populations differing in EMT program activity. Because we have previously identified ZEB1 as the EMT-inducing transcription factor required for RAS-driven transformation in human mammary epithelial cells, we next examined what ZEB1 is sufficient to establish in response to RAS in controlled epithelial models. Genome-wide DNA methylation analysis revealed that ZEB1 drove dedifferentiation and extensive remodeling at developmental and Polycomb-associated loci, whereas RAS activation alone produced little methylome change. Finally, integrative CUT&Tag and transcriptomic analyses demonstrated that ZEB1 establishes bivalent chromatin states and rewires epigenetic regulator networks. Taken together, our findings reveal that cellular pliancy precedes oncogenic stress and identify epigenetic priming as a determinant of oncogenic responsiveness in the human mammary epithelium.

## INTRODUCTION

Tumor initiation has traditionally been viewed as a consequence of the progressive acquisition of oncogenic alterations that confer proliferative and adaptive advantages, ultimately driving malignant transformation ^1–3^. Advances in cancer genomics have strengthened this evolutionary model, revealing that tumors emerge through iterative cycles of genetic diversification and clonal selection that generate extensive spatial and temporal heterogeneity ^4^. Consistent with this framework, tumorigenesis is generally considered a slow, multistep process requiring the accumulation of several independent genetic and epigenetic alterations over years or decades ^5,6^.

However, accumulating evidence indicates that genetic alterations alone cannot fully explain cancer initiation. Identical oncogenic lesions can produce strikingly different outcomes depending on the cellular context in which they occur ^7–9^. Moreover, the rapid emergence of pediatric malignancies, which often harbor remarkably few driver alterations, suggests that the intrinsic properties of the cell-of-origin can profoundly influence susceptibility to transformation and shape the trajectory of tumorigenesis ^10–12^. These observations have established the cell-of-origin as a central determinant of cancer initiation, highlighting lineage identity and differentiation state as key modulators of oncogenic response. In pediatric cancers, the concept of developmental pliancy was initially proposed to describe the intrinsic competence of a specific developmental state to undergo malignant transformation following a defined oncogenic insult ^13^. Extending this notion to adult malignancies, our previous work demonstrated that normal human mammary stem cells possess a unique capacity to withstand aberrant RAS activation and undergo malignant transformation in the absence of detectable genomic instability ^14^. These findings led us to formulate the concept of cellular pliancy, defined as the intrinsic ability of a cell state to accommodate a specific oncogenic perturbation and mount adaptive responses that permit survival and transformation ^11^.

Although considerable attention has focused on transcriptional programs associated with stemness, cellular plasticity, and epithelial-to-mesenchymal transition (EMT), the mechanisms that determine why some normal cells successfully adapt to oncogenic stress while others fail remain poorly understood ^15^. Importantly, most studies have examined cellular responses after oncogenic activation, leaving unresolved whether susceptibility to transformation is induced de novo by oncogenic signaling or instead reflects pre-existing properties encoded within specific cellular states ^16^. We propose that cellular pliancy represents such a pre-existing property. Unlike plasticity, which describes transitions between cellular states, or stemness and EMT, which correspond to specific biological programs, pliancy reflects a cell state’s inherent transformation competence.

Emerging evidence suggests that this competence is rooted in the epigenetic organization of the cell. Epigenome remodeling is increasingly recognized as a major determinant of differentiation dynamics and stress responsiveness, while the partitioning of the genome into permissive and inaccessible chromatin domains contributes to cell type-specific transcriptional responses ^17^. Furthermore, EMT-inducing transcription factors cooperate with epigenetic modifiers to establish transcriptional programs that facilitate cellular adaptation ^18^, and our previous work identified EMT as a major regulatory program associated with pliancy following RAS activation ^14^. We therefore hypothesized that each differentiation state within a lineage possesses a distinct level of cellular pliancy encoded within its epigenetic landscape, and that this property governs both susceptibility to oncogenic transformation and the routes through which tumorigenesis proceeds.

To test this hypothesis, we combined single-cell multiomic profiling of human mammary organoids with inducible RAS activation and complementary analyses of chromatin accessibility, DNA methylation, histone modifications, and transcriptional remodeling in ZEB1-expressing mammary epithelial models. Our findings reveal that cellular pliancy is unevenly distributed across the mammary epithelial hierarchy, is encoded in chromatin accessibility landscapes prior to oncogenic challenge, and is actively regulated through ZEB1-dependent epigenetic remodeling. Together, these results support a model in which cellular pliancy is an epigenetically encoded property of specific epithelial states, established by ZEB1 prior to oncogenic activation, that determines which cells can respond to oncogenic stress.

## RESULTS

### Human mammary organoids preserve the cellular and epigenetic architecture of the native mammary epithelium

To investigate how intrinsic epithelial cell states influence responses to oncogenic stress, we established a workflow combining primary human mammary tissues, organoid cultures, and single-cell multiome profiling. Tissue obtained from reduction mammoplasties was divided into two fractions: one was directly cryopreserved for molecular analyses, whereas the other was used to generate organoid cultures. Following expansion, organoids were subjected to inducible oncogene activation and subsequently analyzed by paired single-cell transcriptomic and chromatin accessibility profiling, enabling simultaneous interrogation of cellular identity and regulatory chromatin states within individual nuclei (**Fig. 1a**).

**Figure 1.**
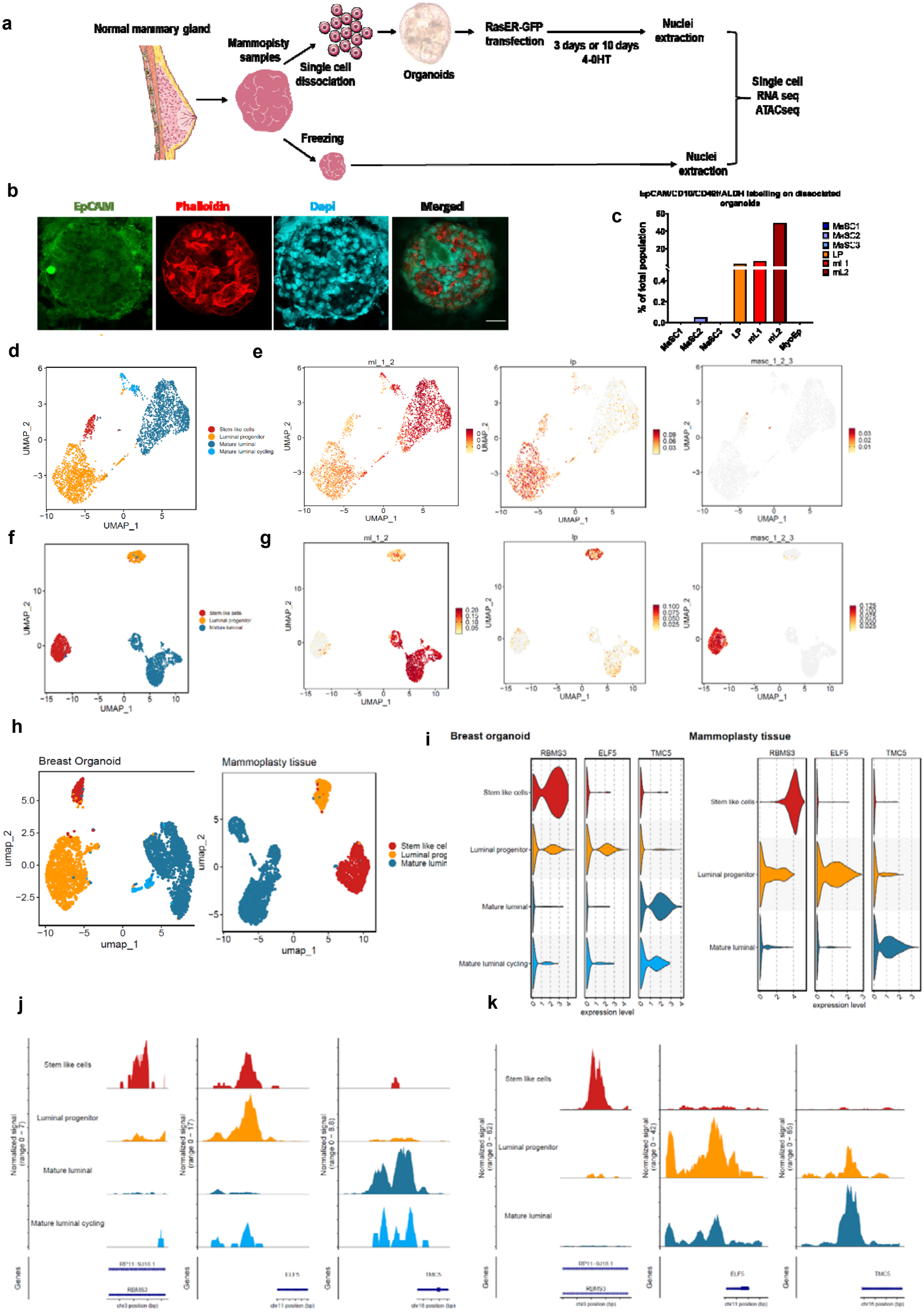
Integrated transcriptomic and chromatin accessibility mapping highlights reveals preservation of mammary lineage states in mammoplasty-derived organoids. **(a)** General workflow for single nuclei extraction and encapsulation from the same mammoplasty or organoid sample with or without RAS induction. From the same sample, one part is dissociated into single cells and one part is cryopreserved. The dissociated cells are cultured as organoids. The amplified organoids are then infected as a cellular suspension with RASER-GFP plasmid or a control plasmid (empty vector-GFP) and once the organoids have reformed, the RAS oncogene is induced for 3 days or 10 days by 4-OHT. After 10 days, the nuclei are extracted from both organoids and frozen samples and then encapsulated for single-cell multiome analysis combining scRNAseq and scATACseq. **(b)** 3D culture model recapitulates mammary hierarchy at phenotypic level. Left, immunofluorescence labeling of (i) EpCAM (green), Phalloidin (red) and DAPI (blue); in mammoplasty-derived organoids with confocal microscopy, scale bar= 100µm. Right, flow cytometry analysis of dissociated organoid stained for EpCAM/CD10/CD49f/ALDH. **(c)** 3D culture model recapitulates mammary hierarchy at single cell transcriptomic level. **(d-e)**: UMAP embedding of cells from the untreated organoid sample based on gene expression profiles. Cells are colored according to **(d)** annotated cell type or **(e)** the computed gene expression signature of the three-breast cancer cell population used for annotation. **(f-g):** UMAP embedding of cells from the mammoplasty sample based on gene expression profiles. Cells are colored according to **(f)** annotated cell type or **(g)** the computed gene expression signature of the three-breast cancer cell population used for annotation. **(i):** UMAP embedding of cells from the untreated organoid sample (left) or mammoplasty sample (right), generated from the integration of gene expression and chromatin accessibility (ATAC) data. Cells are colored according to gene expression alone, illustrating the preservation of these annotations after multimodal integration. **(j-k):** Representative genes illustrating cell population–specific features. Panels show gene expression **(j)** and chromatin accessibility **(k)** for the three marker genes in the mammoplasty sample (right panels) and the organoid one (left panels), illustrating the specific chromatin configuration in the cell’s differentiation states. Genes were selected by crossing the ones from the signature of the three-breast cancer cell population used for annotation with the marker genes (expression and ATAC) from the cell clusters.

Before investigating oncogenic responses, we first assessed whether organoid cultures faithfully recapitulated the organization of the native mammary epithelium. Confocal imaging demonstrated the formation of structured epithelial organoids expressing canonical epithelial markers, while flow cytometric analyses identified the major mammary epithelial compartments based on EpCAM, CD10, CD49f and ALDH expression, as described in our previous study^14^, namely three mammary stem cell (MASC) populations, luminal progenitor population and two mature luminal (mL) populations (**Fig. 1b-c**). These observations indicate that the three-dimensional culture system preserves the phenotypic diversity characteristic of human mammary tissue. Single-cell transcriptomic analyses further confirmed the maintenance of mammary epithelial heterogeneity in culture. Unsupervised clustering identified multiple epithelial populations in both mammoplasty tissues and derived organoids, including mammary stem-like, luminal progenitor, mature luminal and myoepithelial populations (**Fig. 1d-g**). Annotation based on previously established mammary epithelial signatures revealed a strong concordance between the cellular composition of primary tissues and organoids, demonstrating that ex vivo culture preserves the major differentiation states observed in vivo.

To characterize the molecular programs associated with these populations, we performed differential expression analyses and identified the top marker genes defining each cell state (**Extended Data Fig. 1a**). These differentially expressed genes (stem like cells: RBMS3; luminal progenitors: ELF5, and mature luminal cells: TMC5) clearly distinguished the major epithelial populations in both mammoplasty tissue and organoid samples, further supporting the robustness of cell-type annotation. Gene ontology enrichment analyses demonstrated that each population was associated with distinct biological programs (**Extended Data Fig. 1b**). The preservation of population-specific transcriptional signatures and pathway enrichments such as cell junction assembly and mammary gland morphogenesis pathways, between tissues and organoids indicates that cellular identity is maintained not only at the phenotypic level but also at the functional level. Together, these findings establish that organoid cultures retain the major biological characteristics of the native mammary epithelial hierarchy.

Because our study aimed to investigate the epigenetic determinants of oncogenic responsiveness, we next integrated transcriptomic and chromatin accessibility data obtained from the same cells. Cellular populations identified by gene expression remained clearly resolved after multimodal integration, demonstrating strong concordance between transcriptional and chromatin-based annotations (**Fig. 1h**). Importantly, representative lineage-specific genes displayed coordinated patterns of expression and chromatin accessibility in both mammoplasty tissues and organoids (**Fig. 1j-k**), indicating that epithelial cell identities are associated with distinct regulatory chromatin landscapes. The preservation of these chromatin features is particularly noteworthy, as it suggests that the epigenetic programs defining mammary epithelial states are retained during organoid culture. Thus, the major epithelial populations are characterized not only by distinct transcriptional outputs but also by specific chromatin accessibility profiles that reflect their differentiation status. Mammoplasty-derived organoids preserve the cellular hierarchy, transcriptional programs and chromatin architecture of the native mammary epithelium. Discrete epithelial populations with distinct transcriptional and chromatin configurations are therefore present before any oncogenic activation.

### Mammary epithelial populations exhibit divergent responses to oncogenic RAS activation

Having established that mammoplasty-derived organoids preserve the cellular hierarchy and regulatory architecture of the native mammary epithelium **(Fig. 1 and Extended Data Fig.1)**, we next investigated how activation of oncogenic RAS influences epithelial cell-state composition and identity. To this end, organoids were transduced with an inducible oncogenic RAS construct and profiled at 72 hours and 10 days following RAS activation using single-cell multiome sequencing **(Fig. 2a).** This experimental framework enabled the simultaneous characterization of transcriptional and chromatin accessibility changes associated with early and sustained oncogenic signaling. Morphological examination revealed progressive alterations in organoid architecture following RAS activation. While control non-induced organoids maintained typical spherical epithelial structures, RAS-induced organoids displayed changes in cellular organization and morphology that became increasingly evident over time **(Fig. 2b)**. These observations suggest that oncogenic RAS rapidly perturbs mammary epithelial organization, prompting us to investigate the underlying changes in cellular identity at single-cell resolution.

**Figure 2:**
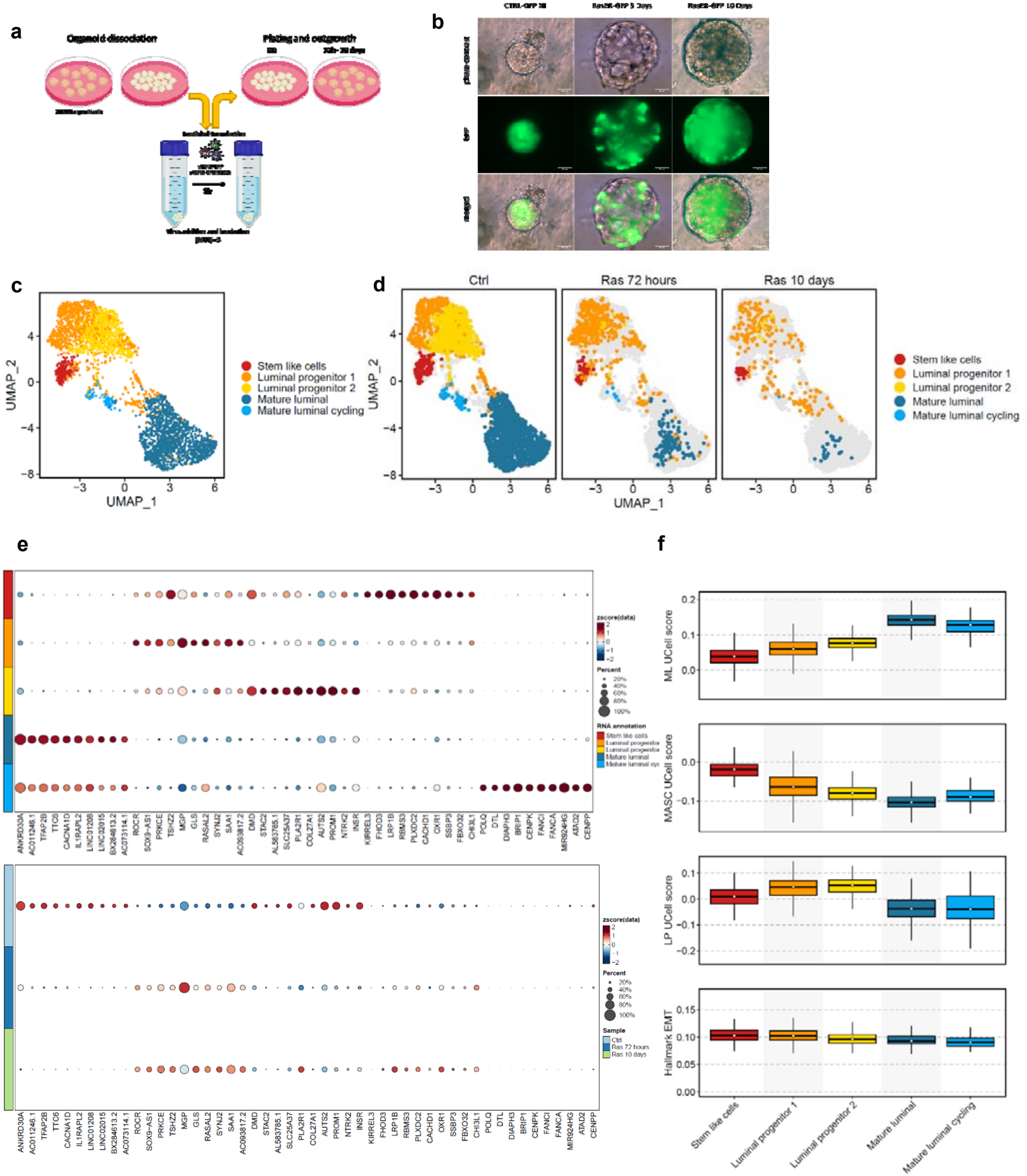
RAS activation drives distinct cellular states in mammoplasty-derived organoids revealed by integrated transcriptomic and chromatin profiling **(a)**: General workflow for RAS induction in mammoplasty-derived organoids. The amplified organoids are dissociated and infected as a cellular suspension with RASER-GFP plasmid or a control plasmid (empty vector-GFP) and once the organoids have reformed, the RAS oncogene is induced for 3 days or 10 days by 4-OHT. After 10 days, the nuclei are extracted and then encapsulated for single-cell multiome analysis combining scRNAseq and scATACseq. **(b):** Representative fluorescent and bright-field images of transduced breast organoids after 1 month post transduction culture, in non-induced condition or in treated condition 3 days and 10 days after induction of RAS. Magnification 40X, Scale bar= 50 μm. **(c):** UMAP embedding of cells from the 3 organoid samples (untreated, ras induced for 72 hours and ras induced for 10 days), generated from the integration of their gene expression profiles. Cells are colored according to annotated cell type. **(d):** UMAP embedding of the integrated dataset comprising the three organoid samples. Each panel highlights the cells from one sample (colored by annotated cell type), while cells from the other samples are shown in grey. **(e):** Dot plot displaying the top 10 marker genes for each cell population in the integrated organoid dataset. Dot color reflects the mean expression level (z-score), while dot size corresponds to the proportion of cells expressing the gene within each population. **(f):** Boxplots showing gene expression signatures scores for mature luminal (ML), luminal progenitors (LP), mammary stem cell (MASC) and Hallmark Epithelial-mesenchymal Transition (EMT) in the organoid integrated dataset. Cells are grouped by annotated clusters, highlighting the enrichment of specific gene signatures that guided cluster annotation.

To define the cellular consequences of oncogenic activation at single-cell resolution, we integrated transcriptomic profiles from non-induced, RAS-72h and RAS-10d organoids. UMAP analysis identified five epithelial populations shared across conditions, including mammary stem-like cells, two distinct luminal progenitor populations, mature luminal cells and cycling mature luminal cells (**Fig. 2c**). Comparison of the transcriptional landscapes across conditions revealed marked changes in the representation of these epithelial populations following RAS activation (**Fig. 2d**). Notably, mature luminal populations appeared progressively underrepresented, whereas stem-like and luminal progenitor populations remained comparatively represented following sustained oncogenic activation. These observations suggest that oncogenic RAS differentially affects mammary epithelial populations, potentially reflecting cell state-specific differences in their susceptibility to oncogenic signaling.

Characterization of cluster-specific marker genes further highlighted the molecular heterogeneity of the mammary epithelial populations. Distinct populations exhibited highly specific transcriptional signatures, consistent with their respective identities (**Fig. 2e and Extended Data Fig. 2a**). The persistence of transcriptionally distinct epithelial populations following RAS activation indicates that oncogenic signaling does not uniformly remodel the mammary epithelial landscape. Comparison of marker gene expression across experimental conditions further revealed changes in lineage-associated transcriptional profiles, including a reduction in the overall expression of several mature luminal markers following RAS activation. These changes are consistent with the differential representation of epithelial populations observed in the integrated UMAP (**Fig. 2d**) and may reflect alterations in epithelial population composition, cellular identity, or combination of both, suggesting that the cellular response to oncogenic activation is influenced by the pre-existing heterogeneity of the mammary epithelium.

To further characterize the molecular identities of the annotated epithelial populations, we evaluated previously defined transcriptional signatures associated with mammary stem cells (MASC), luminal progenitor (LP), mature luminal cells (ML), and epithelial-to-mesenchymal transition (EMT) (**Fig. 2f**). Consistent with their transcriptional annotation, mature luminal populations exhibited higher ML signature scores, whereas luminal progenitor populations displayed higher LP signature scores. Mammary stem-like cells exhibited comparatively high MASC signature scores, further supporting their cellular annotation. Interestingly, stem-like and luminal progenitor populations also exhibited modestly higher EMT-associated signature scores compared with mature luminal populations. The heterogeneity of EMT-associated signature scores within the luminal progenitor compartment further suggests the existence of transcriptionally distinct progenitor states with potentially different degrees of cellular plasticity. These observations raise the possibility that differences in epithelial differentiation state and plasticity may contribute to the heterogeneous cellular response to oncogenic RAS activation.

Consistent with these observations, pathway enrichment analyses further identified distinct biological processes associated with each transcriptional state. Mammary stem-like populations were enriched for developmental and progenitor-associated pathways, whereas luminal populations exhibited signatures linked to epithelial differentiation and tissue-specific functions **(Extended Data Fig. 2b).** Importantly, following RAS induction, several cell populations, including stem-like and luminal progenitor cells, exhibited enrichment of transcriptional programs associated with cellular remodeling, signaling adaptation, and transformation-associated processes. These findings suggest that oncogenic RAS drives extensive reprogramming of epithelial cell states and functions, rather than merely promoting increased proliferation. Collectively, these observations reveal a heterogeneous mammary epithelial response to oncogenic RAS activation, characterized by changes in population representation and distinct lineage, and plasticity associated transcriptional features. These findings raise the possibility that the differentiation state and regulatory properties of mammary epithelial cells influence their ability to accommodate oncogenic signaling, thereby shaping the earliest cellular events associated with tumor initiation.

### Chromatin accessibility distinguishes mammary epithelial states with divergent responses to oncogenic RAS

The differential responses to oncogenic RAS observed across mammary epithelial populations prompted us to investigate whether these distinct behaviors were associated with pre-existing differences in chromatin organization. To address this question, we leveraged the multiome dataset to jointly analyze transcriptomic and chromatin accessibility profiles across untreated, RAS-72h and RAS-10d organoids. We first compared cellular organization across transcriptomic, chromatin accessibility, and integrated multimodal representations. The major epithelial populations identified through RNA-based clustering remained highly preserved when cells were projected using chromatin accessibility profiles alone or following multimodal integration (**Fig. 3a**). The strong concordance between these modalities indicates that the cellular identities observed after RAS activation are not solely defined by transcriptional programs but are also embedded within distinct chromatin accessibility landscapes.

**Figure 3:**
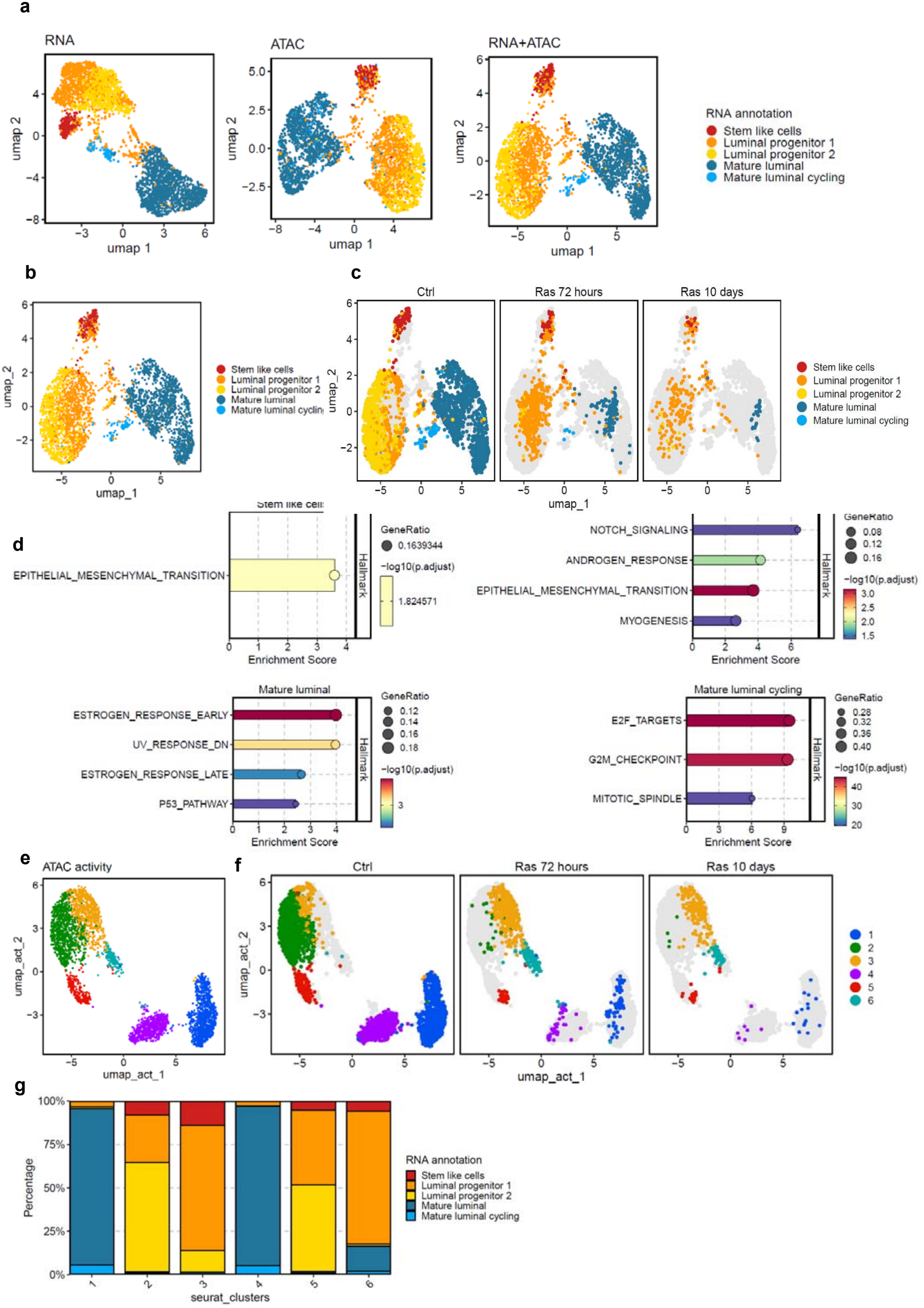
Integrated transcriptomic and chromatin accessibility landscapes reveal distinct mammary epithelial regulatory states associated with oncogenic RAS activation. **(a):** UMAP embedding of cells from non-induced mammary organoids and organoids following 72 hours or 10 days of oncogenic RAS induction, generated using gene expression profiles alone (**left**), chromatin accessibility profiles alone (**center**), or integrated gene expression and chromatin accessibility profiles (**right**). Cells are colored according to RNA-based cell-type annotations, illustrating the correspondence between transcriptional identities and the different molecular representations. **(b-c):** UMAP embedding of cells from the 3 organoid samples (untreated, RAS-induced for 72 hours and RAS-induced for 10 days), generated from the integration of gene expression and chromatin accessibility (ATAC) data. Cells in **A** are colored according to gene expression alone, illustrating the preservation of these annotations after multimodal integration. Each panel on (**b)** highlights the cells from one sample (colored by annotated cell type), while cells from the other samples are shown in grey. **(d):** Enriched pathways from the Hallmark MSigDB database identified using marker genes from each cell population in the integrated organoid dataset. Bar length represents the enrichment score, dot size indicates the gene ratio, and color represents the −log10-transformed adjusted p-value. **(e):** UMAP representation of cells from non-induced and RAS-induced mammary organoid samples, clustered based on gene activity scores inferred from chromatin accessibility data. Cells are colored according to their activity-defined cluster identity. **(f):** Condition-specific representations of the gene activity-based UMAP shown in (e). Cells originating from each experimental condition are highlighted and colored according to their activity-defined cluster identity, while all other cells from the remaining conditions are shown in grey, illustrating the contribution of each sample to the integrated clusters. **(g):** Stacked bar plot showing, for each activity cluster, the relative proportion of cells assigned to gene expression–based annotations derived from matched multiome data, illustrating the correspondence between clusters defined by predicted gene activity and transcriptional cell-type annotations.

To further examine the effect of oncogenic activation on these regulatory states, we visualized the contribution of each experimental condition within the integrated multiome space. Cells from non-induced, RAS-72h and RAS-10d organoids occupied the same broad epithelial compartments but exhibited notable differences in their representation across clusters (**Fig. 3b-c**). Consistent with the transcriptomic analysis, RAS activation was associated with changes in the relative representation of epithelial states already detectable in non-induced organoids, rather than the emergence of clearly new distinct cellular populations, suggesting that cellular responses occur within an already established regulatory framework. To characterize the biological programs associated with these populations, we performed Hallmark pathway enrichment analyses using cluster-specific marker genes (**Fig. 3d**). Stem-like cells and luminal progenitor 1 cells exhibited enrichment of epithelial-to-mesenchymal transition (EMT)-associated programs, with the latter also displaying enrichment of Notch signaling and androgen response signatures. Mature luminal cells were characterized by enrichment of estrogen response and p53-associated programs, whereas cycling mature luminal cells exhibited enrichment of cell cycle-associated programs, including E2F targets, G2M checkpoint, and mitotic spindle signatures. These observations indicate that each epithelial population possesses a unique functional identity that may influence its capacity to respond to oncogenic perturbation.

To further investigate the relationship between chromatin accessibility and transcriptional identity, we inferred predicted gene activity scores from ATAC profiles. Unsupervised clustering of activity scores identified six distinct clusters within the integrated dataset (**Fig. 3e**). Notably, the contribution of non-induced and RAS-induced samples was unevenly distributed across these activity-defined clusters (**Fig. 3f**), with several clusters becoming less represented following oncogenic activation, mirroring the population shifts observed in the transcriptomic analysis. These findings suggest that the differential representation of epithelial states following RAS activation is reflected in both transcriptional and chromatin accessibility landscapes.

Comparison of activity-defined clusters with transcriptionally annotated populations revealed a substantial correspondence between inferred gene activity profiles and epithelial identity (**Fig. 3g**). Although the correspondence was not strictly one-to-one, chromatin accessibility-derived gene activity profiles captured the major epithelial identities identified by RNA sequencing, while revealing additional heterogeneity within transcriptionally defined populations. Given the relative persistence of luminal progenitor populations following RAS activation, we next investigated the molecular differences between the two luminal progenitor populations identified within the integrated dataset. Hallmark EMT signature scoring demonstrated significantly higher EMT-associated activity in one luminal progenitor population compared with the other (**Extended Data Fig. 3a**). Gene set enrichment analysis further supported the enrichment of EMT-related transcriptional programs in this subgroup (**Extended Data Fig. 3b**), while additional pathway analysis revealed broader differences involving cellular adaptation and lineage-associated programs (**Extended Data Fig. 3c**).

Given the central role of epigenetic regulation in maintaining and modulating cellular identity, we next examined chromatin regulators differentially associated with these luminal progenitor states. By integrating accessibility and expression data, we identified several epigenetic regulators, including PHF21A, SMARCA4, and CDYL2, that displayed population-specific patterns of chromatin accessibility and transcriptional profiles (**Extended Data Fig. 3d-e**). EMT program activity was the feature most strongly distinguishing the two luminal progenitor states, and the EMT-high population was the one enriched for adaptive transcriptional responses. PHF21A, SMARCA4 and CDYL2 were preferentially accessible and expressed in this same population, foreshadowing the epidriver network described below. These observations identify an association between EMT-related transcriptional features and distinct epigenetic regulatory profiles within the luminal progenitor compartment, providing a rationale for investigating the functional contribution of these chromatin regulators to the response to oncogenic RAS.

Our previous work demonstrated that RAS-driven transformation of human mammary epithelial cells requires ZEB1-dependent epithelial-to-mesenchymal plasticity, with CRISPR-mediated inactivation of ZEB1 abolishing the emergence of CD24−/low/CD44+ cells, anchorage-independent growth, and mammosphere-forming capacity^19^. We also previously showed that ZEB1 is enriched in normal mammary stem cells^14^. The present data extend these previous findings by demonstrating that an EMT-high, epigenetically distinct luminal progenitor state is already present before oncogenic activation. Chromatin accessibility-derived profiles recapitulated the major epithelial identities defined by transcription, while RAS activation preferentially altered the representation of pre-existing epithelial states. Notably, the two luminal progenitor populations differed in EMT-associated transcriptional programs and in the accessibility and expression of chromatin regulators. Collectively, these findings support a model in which pre-existing differences in epithelial identity and epigenetic organization influence the capacity of mammary epithelial cells to accommodate oncogenic signaling, rather than cellular plasticity arising exclusively as a consequence of oncogenic activation.

### Adaptive and apoptotic trajectories originate from distinct epithelial states

To investigate the relationship between mammary epithelial states in the context of oncogenic activation, we reconstructed putative epithelial differentiation trajectories using Slingshot pseudotime analysis on the integrated multiome dataset. Projection of pseudotime values onto the integrated UMAP identified two principal trajectories originating from mammary stem-like populations (**Fig. 4a**). These trajectories diverged within the luminal progenitor compartment, with one extending toward mature luminal populations and the other remaining predominantly associated with luminal progenitor states. This branching organization prompted us to investigate whether distinct epithelial differentiation trajectories were associated with divergent transcriptional responses to oncogenic RAS activation.

**Figure 4:**
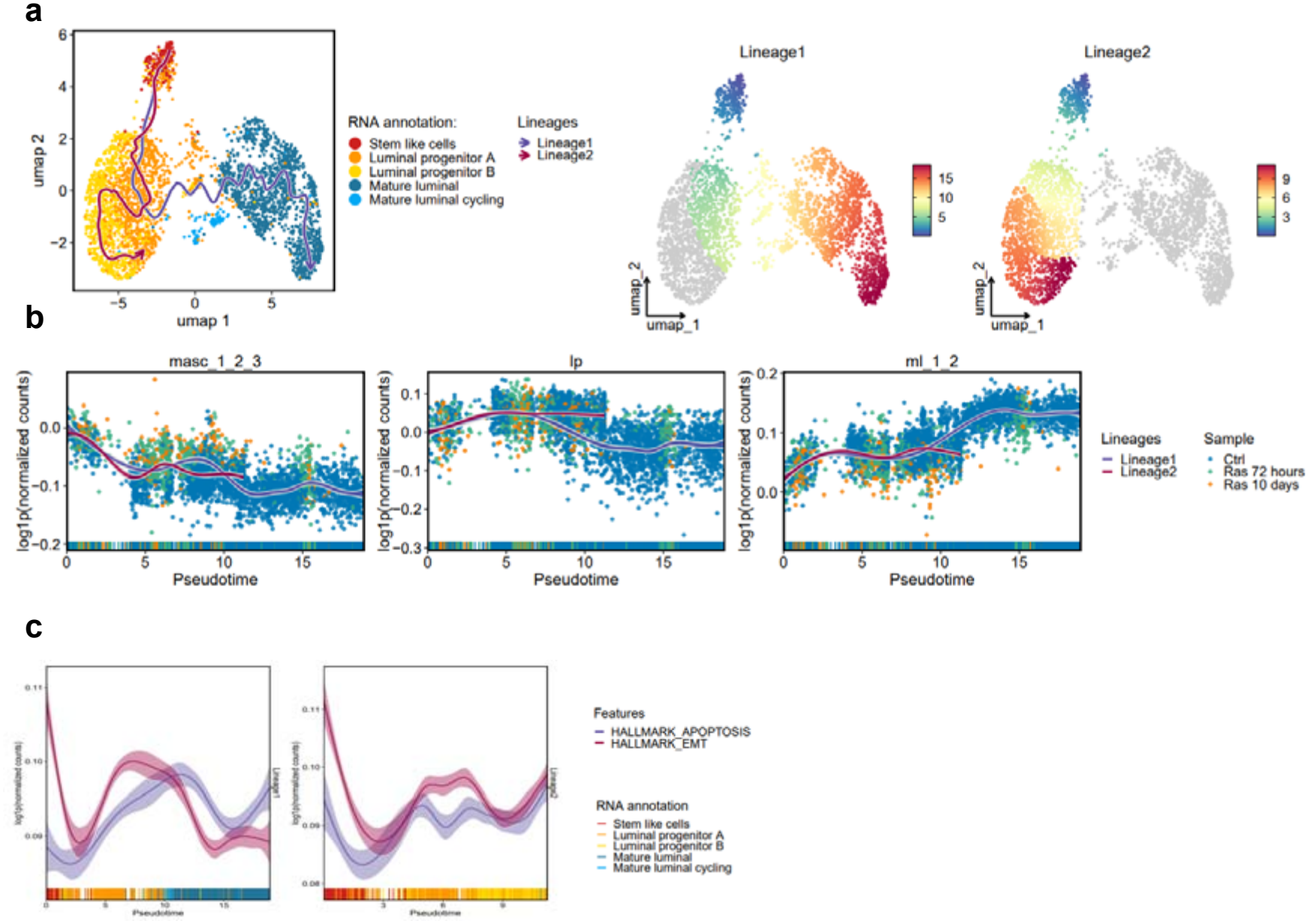
Pseudotemporal trajectory analysis reveals dynamic gene expression changes along mammary epithelial differentiation lineages. **(a)** UMAP embedding of cells from the 3 organoid samples (untreated, RAS-induced for 72 hours and RAS-induced for 10 days), generated from the integration of gene expression and chromatin accessibility (ATAC) data. Cell clusters, defined by RNA-based annotation, are color-coded by cell type (left). Slingshot-inferred differentiation trajectories originating from stem-like cells are overlaid, identifying two distinct lineages (Lineage 1 and Lineage 2). Pseudotime values along each lineage are projected onto the UMAP (right). **(b)** Dynamic expression of mammary stem cell (masc_1_2_3), luminal progenitor (lp), and mature luminal (ml_1_2) UCell signature scores along pseudotime for Lineage 1 and Lineage 2. Each dot represents a single cell, colored by sample (control, Ras 72h, Ras 10 days). Smoothed expression trends are shown for each lineage. **(c)** Dynamics of Hallmark Apoptosis and Hallmark Epithelial-to-Mesenchymal Transition (EMT) UCell scores along pseudotime for Lineage 1 (left) and Lineage 2 (right), with cells colored by annotated cell type.

To characterize the biological features associated with these trajectories, we examined the distribution of mammary epithelial signature scores along pseudotime. Both lineages exhibited progressive changes in mammary stem cell (MASC), luminal progenitor (LP), and mature luminal (ML) signature scores (**Fig. 4b**). The two trajectories shared an initial reduction in stem cell-associated signature scores but diverged in their differentiation-associated transcriptional profiles. Lineage 1 exhibited a progressive increase in mature luminal signature scores, whereas Lineage 2 maintained higher luminal progenitor-associated scores without acquiring the same degree of mature luminal features. These observations suggest that the two inferred trajectories capture distinct differentiation-associated transcriptional states within the mammary epithelium.

To further characterize these divergent trajectories, we next analyzed hallmark apoptosis and epithelial-to-mesenchymal transition (EMT) signature scores along pseudotime (**Fig. 4c**). Both lineages exhibited dynamic changes in apoptosis- and EMT-associated transcriptional programs, although their relative patterns differed along pseudotime. Lineage 1 displayed a relative predominance of apoptosis-associated scores over EMT-associated scores at intermediate to late pseudotime, whereas Lineage 2 maintained comparatively higher EMT-associated scores over much of its trajectory. This EMT-enriched trajectory is particularly notable given the observations from **Extended Data Fig. S3**, where a subset of luminal progenitor cells exhibited enhanced EMT activity together with increased expression and accessibility of epigenetic regulators associated with adaptive cellular responses. The distribution of non-induced and RAS-induced cells along the inferred trajectories further revealed differences in the representation of epithelial states across experimental conditions. Rather than demonstrating the emergence of entirely new RAS-specific trajectories, these observations suggest that oncogenic activation is associated with changes in the representation of cells along differentiation-associated trajectories already detectable within the mammary epithelial landscape. Notably, the trajectory maintaining progenitor-associated features was associated with the EMT-high luminal progenitor population identified in the preceding analyses, whereas the trajectory extending toward mature luminal differentiation exhibited more prominent apoptosis-associated transcriptional features at later pseudotime.

These findings suggest that mammary epithelial populations differ in their capacity to accommodate oncogenic stress, potentially favoring distinct cellular outcomes associated with differentiation, apoptosis, or adaptive programs characterized by EMT-related features. The adaptive branch originated specifically in the EMT-high luminal progenitor population defined of the epithelial compartment between day 0 and day 10, whereas EMT-low populations fed the apoptotic branch.

Collectively, these observations link the divergent epithelial trajectories to the transcriptional and epigenetic heterogeneity identified within the luminal progenitor compartment, raising the possibility that pre-existing regulatory states predispose epithelial cells to distinct outcomes following oncogenic activation. This prompted us to investigate whether such divergent cellular responses are also associated with differences in DNA methylation landscapes.

### ZEB1 establishes a distinct DNA methylation landscape prior to oncogenic activation

Having established that specific epithelial states display enhanced responsiveness to oncogenic RAS, we next sought to determine whether ZEB1, a key regulator of epithelial plasticity previously implicated in oncogenic transformation, contributes to epigenetic remodeling prior to oncogenic activation. To address this question, we generated a series of human mammary epithelial cell models comprising immortalized HME cells, inducible HME-RASER cells, and HME-RASER cells constitutively expressing ZEB1 (**Fig. 5a**). This experimental system enabled the investigation of genome-wide DNA methylation changes associated with oncogenic signaling, ZEB1 expression, or their combination.

**Figure 5:**
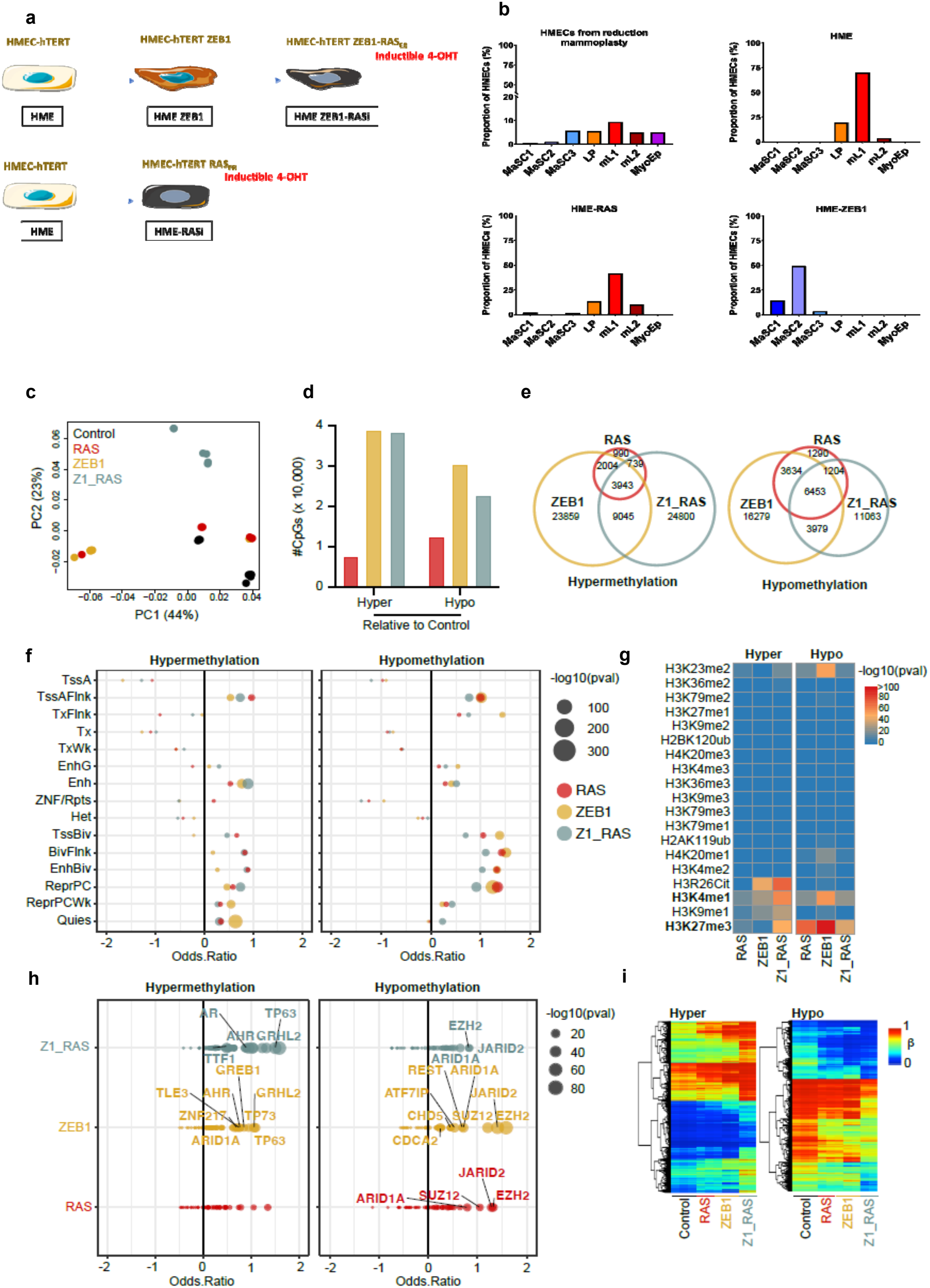
ZEB1 expression is associated with extensive DNA methylation remodeling at developmental and Polycomb-associated regulatory regions. **(a)** Schematic representation of the generated cell lines. Primary human mammary epithelial cells (HMECs) were immortalized by hTERT, and named HME thereafter. A retroviral inducible pLNCX2-expression vector containing an inducible activation of H-RASV12 by 4-hydroxytamoxifen was transduced into HME cells to generate HME-RASER cells. Constitutive ZEB1 transduction into HME-derived cells led to HME-RASER-ZEB1 cells. **(b)** Quantification of the relative proportion of cells in HME, HME-RAS and HME-ZEB1 generated cell lines presenting features of each of the MASC1, MASC2, MASC3, LP, mL1, mL2 and MyoEp populations, assessed by flow cytometry using EpCAM/CD10/CD49f/ALDH. **(c)** Principal Component Analysis (PCA) of global DNA methylation (Illumina Infinium MethylationEPIC array v1.0) among HME (Control, n = 9), HME-RAS (RAS, n = 6), HME-ZEB1 (ZEB1, n = 9), and HME-ZEB1-RAS (Z1_RAS, n = 6) cell lines. **(d)** Number of differentially methylated CpGs that either gained (Hyper) or lost (Hypo) DNA methylation in the respective HME cell lines (color key from C applies) relative to the Control cells (|logFC| >= 1.0, adjPVal <= 0.001). **(e)** Venn diagrams demonstrating overlap of differentially methylated CpGs among HME derived cell lines for Hypermethylation (left) and Hypomethylation (right). **(f)** ChromHMM state enrichment analysis for Hyper- and Hypomethylated CpGs among HME derived cell lines. TssA, TssAFlnk = Transcription Start Site annotations; TxFlnk, Tx, TxWk = gene body associated annotations; EnhG, Enh = Enhancer associated annotations; ZNF/Rpts, Het = heterochromatin associated annotations; TssBiv, BivFlnk, EnhBiv, ReprPC, ReprPCWk = Polycomb Repressive Complex (PRC) associated annotations; Quies = Quiescent chromatin. **(g)** Histone modification consensus enrichment analysis for differentially methylated CpGs among HME derived cell lines. Color intensity represents −log10(P value). **(h)** Transcription factor Binding Site (TFBS) consensus enrichment analysis for differentially methylated CpGs among HME derived cell lines. Dot size represents −log10(P value), and color indicates the experimental condition. Selected enriched factors are annotated. **(i)** Heatmaps demonstrating DNA methylation levels (β-value) across HME derived cell lines for identified differentially methylated CpG loci identified in (D), separately for hypermethylated and hypomethylated CpGs. The color scale represents DNA methylation β-values ranging from 0 (unmethylated) to 1 (fully methylated).

We first assessed the impact of these manipulations on mammary epithelial cell-state composition. Flow cytometric analysis revealed that ZEB1 expression substantially altered the distribution of epithelial populations, promoting the representation of stem-like and progenitor-associated cell states relative to more differentiated populations (**Fig. 5b**). These observations suggested that ZEB1 influences epithelial cell identity and prompted us to investigate whether these phenotypic alterations are accompanied by broader epigenetic remodeling.

To assess the global relationships among the methylation profiles, we performed principal component analysis. Samples segregated primarily according to ZEB1 status rather than RAS activation, with ZEB1-expressing cells forming distinct clusters separated from control and RAS-only samples (**Fig. 5c**). These results indicate that ZEB1 contributes more strongly to methylome variation than oncogenic RAS itself and identify ZEB1 as the dominant determinant of methylome organization in this model. Genome-wide DNA methylation profiling revealed striking differences between experimental conditions. Quantification of differentially methylated CpGs demonstrated that ZEB1 expression induced extensive hypermethylation and hypomethylation events, whereas RAS activation alone produced comparatively modest methylation changes (**Fig. 5d**). Notably, comparison of differentially methylated CpGs across these HMEC-derived cell lines revealed both shared and condition-specific methylation changes, with a substantial proportion of differentially methylated loci being specific to ZEB1-expressing cells, either in the absence or presence of oncogenic RAS activation (**Fig. 5e**). These findings suggest that ZEB1 establishes a distinct DNA methylation landscape upon which subsequent oncogenic signaling acts.

To determine the genomic context of these methylation changes, we examined their distribution across chromatin states. Differentially methylated CpGs were significantly enriched within Polycomb-repressed domains, bivalent chromatin regions, promoter-associated elements and enhancer regions (**Fig. 5f**). These regulatory compartments are frequently associated with developmental genes and cellular fate determinants, suggesting that ZEB1-mediated methylation remodeling preferentially targets loci involved in the maintenance of cellular identity rather than indiscriminately affecting the genome. Consistent with this notion, histone modifications related to poised-Polycomb regulation (H3K4me1, H3K27me3) were significantly enriched among the differentially methylated CpGs (**Fig. 5g**). Additionally, transcription factor and chromatin regulator enrichment analyses identified significant associations with developmental regulators and Polycomb-associated factors, including GRHL2, TP63, ARID1A, EZH2, SUZ12 and JARID2 (**Fig. 5h**). The recurrent enrichment of PRC2-associated components is particularly notable, as these factors play central roles in developmental gene repression and bivalent chromatin regulation. These findings suggest that ZEB1-mediated methylation changes converge on pathways governing cellular identity and developmental plasticity, supporting a model in which ZEB1 establishes a distinct epigenetic landscape enriched for developmental and Polycomb-associated regulatory programs.

Collectively, these results demonstrate that ZEB1 is a major driver of epigenetic remodeling in mammary epithelial cells. Rather than acting solely as a transcriptional regulator of EMT, ZEB1 induces widespread DNA methylation changes (**Fig. 5i**) targeting developmental regulators, Polycomb-associated loci and bivalent chromatin domains. The establishment of this distinct DNA methylation landscape prior to oncogenic activation raises the possibility that ZEB1-mediated epigenetic remodeling contributes to cellular plasticity, potentially creating a regulatory context permissive to subsequent oncogenic adaptation.

### ZEB1-associated remodeling of H3K4me3, H3K27me3 and bivalent chromatin domains accompanies oncogenic adaptation

The DNA methylation analyses indicated that ZEB1 preferentially remodels developmental and Polycomb-associated regulatory regions, suggesting that ZEB1 may exert its effects through broader chromatin reorganization. To investigate whether these epigenetic differences extend to the organization of active and repressive chromatin, we performed integrative CUT&Tag and transcriptomic analyses in RAS and ZEB1-RAS cells at both early (day 3) and later (day 10) stages following oncogenic activation, focusing on the activating histone mark H3K4me3, the repressive mark H3K27me3, and putative bivalent chromatin domains defined by overlapping enrichment of both histone modifications (**Fig. 6a**, **Extended Data Fig. 4a**).

**Figure 6.**
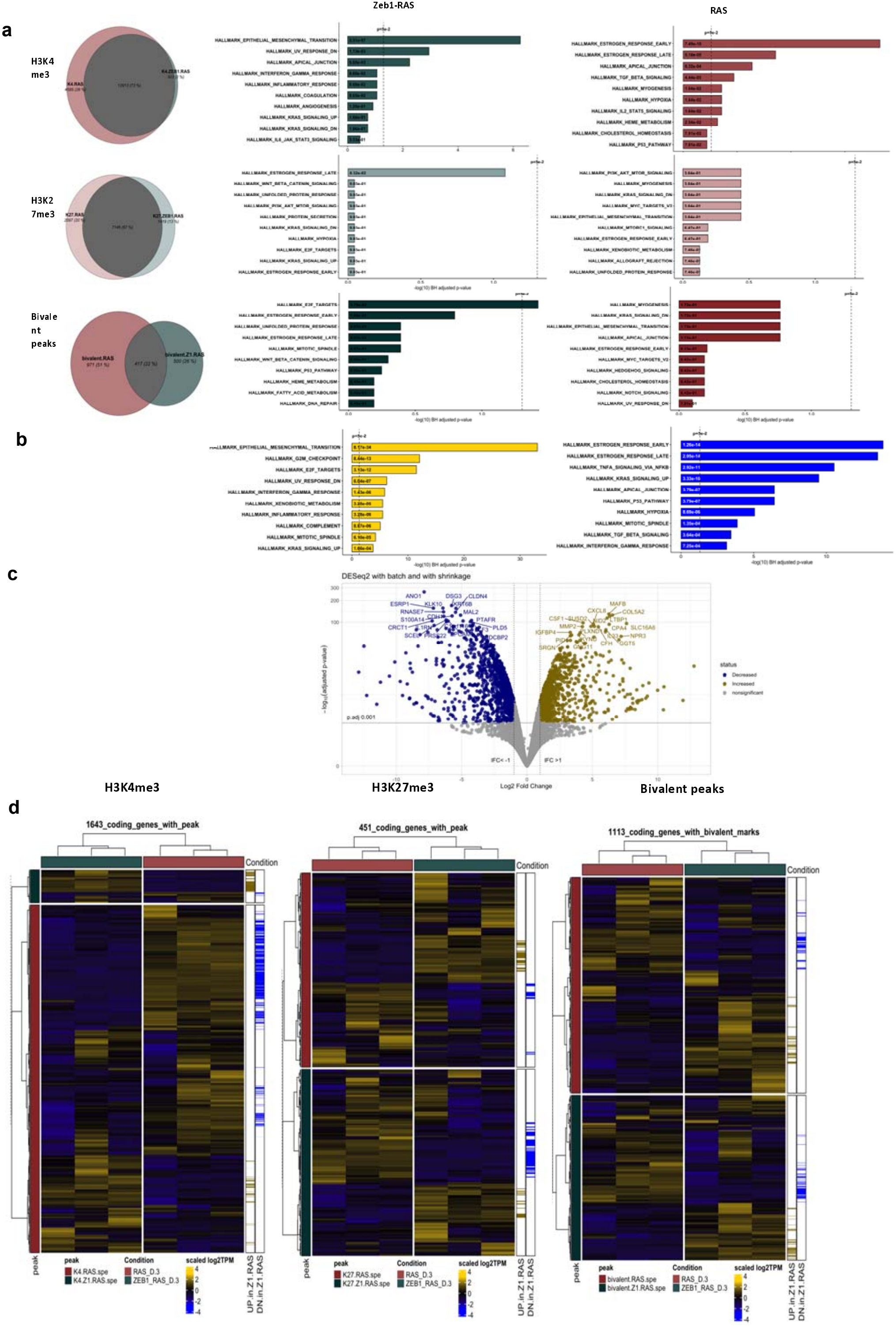
Integrative transcriptomic and CUT&Tag analysis reveals H3K4me3 and H3K27me3-dependent regulation in the context of ZEB1 at day 3 post-induction of RAS. **(a)** Venn diagram (left) and pathway enrichment analysis (right) of Hallmark genes with H34Kme3 (upper panel), H3K27me3 (middle panel) or common H3K4me3 and H3K27me3 bivalent peaks (lower panel) associated with gene promoters, between ZEB1-RAS (green) or RAS (red) expressing cells. **(b-c)** Differential expression analysis between ZEB1-RAS and RAS cells. Volcano plot **(b)** and pathway enrichment analysis **(c)** for differentially upregulated (yellow) and downregulated genes (blue) in ZEB1-RAS cells compared to RAS cells. **(d)** Heatmaps integrating expression of genes and the presence of specific H3K4me3 (left), H3K27me3 (center) and bivalent (right) peaks in ZEB1-RAS and RAS cells.

We first compared the repertoire of genes associated with H3K4me3, H3K27me3 and bivalent chromatin states in RAS and ZEB1-RAS cells. On day 3, CUT&Tag analyses revealed a substantial overlap in the genes associated with H3K4me3 and H3K27me3 between the two conditions, alongside condition-specific chromatin configurations. Notably, genes associated with putative bivalent domains exhibited greater divergence between RAS and ZEB1-RAS cells (**Fig. 6a**). Pathway enrichment analyses revealed distinct biological programs associated with these condition-specific chromatin states. Genes specifically associated with H3K4me3 in ZEB1-RAS cells were enriched for EMT-related programs, whereas those specifically associated with H3K4me3 in RAS cells were predominantly enriched for estrogen-responsive and epithelial identity-associated programs. Genes associated with ZEB1-RAS-specific bivalent domains also exhibited enrichment for cell-cycle-related programs, including E2F targets. Similar chromatin-associated pathway enrichments were observed at day 10 (**Extended Data Fig. 4a**), indicating that differences in chromatin organization associated with ZEB1 expression are not transient but persist during sustained oncogenic activation.

To determine the transcriptional consequences of these chromatin changes, we next compared gene expression profiles between RAS and ZEB1-RAS cells. At day 3, differential expression analysis identified numerous genes significantly upregulated or downregulated in the presence of ZEB1 (**Fig. 6b**). Pathway enrichment analysis revealed that upregulated genes were predominantly associated with EMT, alongside cell-cycle progression and inflammatory signaling, whereas downregulated genes were enriched for estrogen-responsive programs, epithelial junction-associated features and other signaling pathways (**Fig. 6c**). These transcriptional differences are consistent with a shift away from differentiated epithelial identity toward a more plastic cellular state in ZEB1-expressing cells. Importantly, a similar pattern of transcriptional remodeling was observed at day 10 (**Extended Data Fig. 4b-c**), demonstrating that the influence of ZEB1 on gene expression persists following sustained oncogenic activation.

To directly connect chromatin organization with transcriptional outputs, we integrated gene expression profiles with CUT&Tag-derived histone modification data. At day 3, genes associated with condition-specific H3K4me3, H3K27me3 and bivalent peaks exhibited distinct transcriptional profiles between RAS and ZEB1-RAS cells (**Fig. 6d**). Condition-specific H3K4me3 and H3K27me3 enrichment was associated with differences in gene expression, although these relationships were not uniformly activating or repressive. Notably, a subset of differentially expressed genes was associated with putative bivalent chromatin domains, highlighting the complexity of the relationship between chromatin configuration and transcriptional regulation in the context of ZEB1 expression. These findings suggest that ZEB1-associated transcriptional remodeling involves changes across both active and repressive chromatin environments, including regulatory regions characterized by overlapping H3K4me3 and H3K27me3 enrichment.

The same organization was observed at day 10 (**Extended Data Fig. 4d**). ZEB1 therefore establishes stable chromatin programs rather than transient alterations accompanying immediate oncogenic responses. Bivalent chromatin is a hallmark of transcriptionally poised genes that remain competent for rapid activation or repression in response to environmental cues and has been implicated in the regulation of developmental genes. The persistence of these domains in ZEB1-expressing cells suggests that ZEB1 promotes the maintenance of developmental plasticity by preserving key regulatory genes in a responsive chromatin configuration. Such an organization would allow cells to rapidly engage alternative transcriptional programs upon oncogenic challenge while avoiding irreversible commitment to a differentiated state. ZEB1 reshaped both active and repressive chromatin while retaining developmental regulators within bivalent domains, and these configurations persisted from day 3 to day 10.

Collectively, these findings extend our DNA methylation analyses by revealing a broader reorganization of active, repressive and putative bivalent chromatin states associated with ZEB1 expression. Rather than imposing a single transcriptional program, ZEB1 may contribute to the establishment of a regulatory landscape that influences the range of transcriptional responses available to epithelial cells following oncogenic activation.

### ZEB1-dependent chromatin remodeling targets epigenetic regulators and establishes self-reinforcing regulatory networks

The analyses of DNA methylation, H3K4me3, H3K27me3 and bivalent chromatin domains revealed that ZEB1 extensively remodels developmental regulatory programs. We next sought to determine whether this remodeling also affects the epigenetic machinery itself. To address this question, we focused on epigenetic regulator genes, described by Halaburkova and colleagues ^20^, and investigated how alterations in chromatin state influence their expression and regulatory interactions (**Fig. 7a**). To determine whether epigenetic regulators themselves are subject to this remodeling, we integrated differential gene expression analyses with the CUT&Tag datasets generated in Figure 6. Restricting the analysis to known epigenetic regulators revealed extensive transcriptional alterations among chromatin regulators associated with H3K4me3-, H3K27me3- or bivalent-marked regions (**Fig. 7b**). Importantly, both upregulated and downregulated epigenetic regulators were identified, indicating that ZEB1 remodels multiple layers of the epigenetic regulatory machinery rather than activating a single chromatin pathway. The association of these epigenetic regulators with distinct chromatin states is particularly notable. Among the most significantly differentially expressed regulators linked to bivalent domains were BRD2, SMARCA2, CHD3 and FBXL19, suggesting that genes encoding chromatin regulators themselves can be maintained in developmental poised states. The association of genes encoding chromatin regulators with putative bivalent domains extends the concept of epigenetic priming beyond developmental target genes, raising the possibility that the epigenetic machinery may itself be subject to dynamic regulation during early oncogenic adaptation.

**Figure 7.**
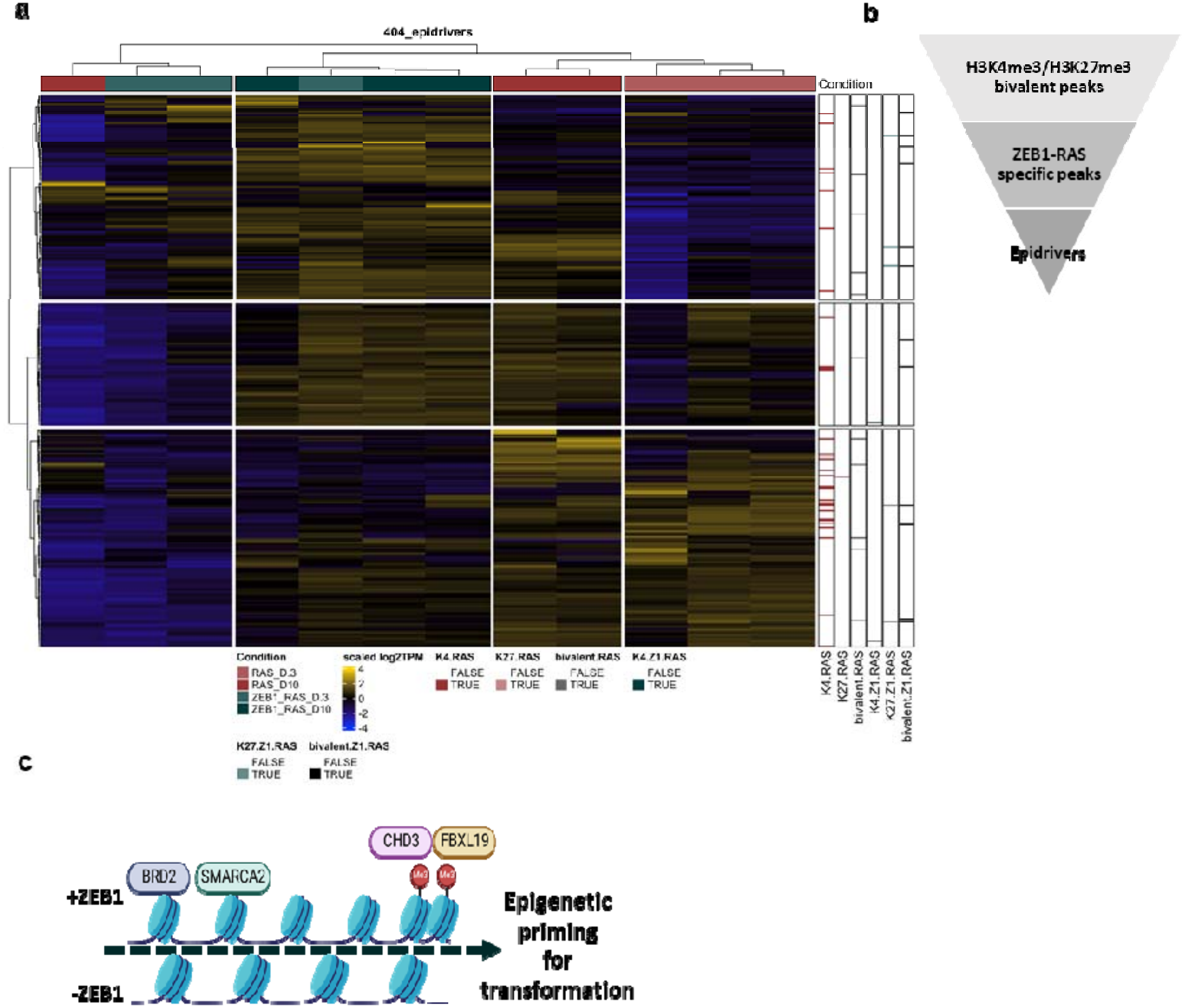
Epigenetic regulator genes associated with H3K4me3 and H3K27me3 marks regulate the response to RAS activation. **(a)** Schematic representation of the analysis flow. **(b)** Heatmap of differential expression analysis of epigenetic driver genes (epigenetic regulators) presenting a specific H3K4me3, H3K27me3 and bivalent peaks in ZEB1-RAS and RAS cells.**(c)** Model of epigenetic priming for transformation driven by ZEB1.

We next characterized the genomic distribution of H3K4me3, H3K27me3 and bivalent peaks across the genomic sequence of BRD2, SMARCA2, CHD3 and FBXL19. Consistent with the widespread chromatin remodeling observed in Figure 6, these histone modifications displayed distinct distributions relative to transcription start sites and gene regulatory elements (**Extended Data Fig. 5a-e**). H3K4me3 peaks were predominantly associated with promoter-proximal regions characteristic of transcriptionally active genes, whereas H3K27me3 peaks were enriched at repressed regulatory domains. Bivalent peaks exhibited an intermediate distribution consistent with developmentally poised loci. These observations further support the notion that ZEB1 remodels chromatin states at genes involved in cellular identity and developmental regulation.

To investigate the functional relationships among these epigenetic regulators, we performed network analysis on the most strongly upregulated genes in ZEB1-RAS cells (**Fig. 7c**). This analysis revealed extensive connectivity among chromatin regulators, forming highly interconnected regulatory modules. Rather than acting as isolated factors, these epigenetic regulators participated in coordinated networks involving chromatin remodeling complexes, histone-associated proteins, transcriptional regulatory machinery, developmental signaling and epigenetic maintenance. This interconnected organization raises the possibility that epigenetic regulators serve as both targets and potential mediators of ZEB1-associated chromatin remodeling. In this framework, changes in chromatin organization at genes encoding epigenetic regulators may alter their expression, which could, in turn, contribute to further remodeling of the epigenetic landscape. Indeed, ZEB1 initially remodels chromatin at developmental and regulatory loci, but this remodeling subsequently alters the expression of chromatin regulators that further shape the epigenetic landscape. As a result, epigenetic regulators become both drivers and targets of chromatin remodeling, creating a second-order regulatory layer with the potential to reinforce and maintain cellular plasticity during oncogenic adaptation.

Based on these observations, we propose a model of ZEB1-mediated epigenetic priming for transformation (**Fig. 7d**). In the absence of ZEB1, the existing epigenetic organization may constrain the repertoire of transcriptional responses available to epithelial cells following oncogenic activation. In contrast, ZEB1 expression is associated with extensive DNA methylation remodeling, reorganization of active and repressive histone modifications, and altered expression of interconnected epigenetic regulators. Together, these changes may contribute to the establishment of more permissive regulatory landscape, facilitating the engagement of alternative transcriptional programs upon oncogenic challenge. By influencing both the epigenetic landscape and the machinery responsible for its regulation, ZEB1 may promote a self-reinforcing state of epigenetic pliancy that increases epithelial competence for oncogenic adaptation and subsequent transformation.

## DISCUSSION

The determinants of early oncogenic responses remain one of the fundamental unanswered questions in cancer biology. Although oncogenic mutations are considered the initiating drivers of transformation, identical lesions frequently produce distinct biological outcomes depending on the cellular context in which they arise. Combining single-cell multiomics, trajectory reconstruction, DNA methylation profiling and chromatin mapping, we find that the normal mammary epithelium is intrinsically heterogeneous, composed of populations occupying discrete transcriptional and chromatin states before RAS activation. Exposed to the same oncogenic stimulus, these populations exhibited divergent responses, reflected by changes in their relative representation and by distinct differentiation-, apoptosis- and EMT-associated transcriptional programs. Chromatin accessibility derived profiles recapitulated transcriptionally defined epithelial cell identities, highlighting the relationship between chromatin organization and epithelial identity. In complementary human mammary epithelial cell models, ZEB1 expression promoted phenotypic changes associated with epithelial plasticity and extensive DNA methylation remodeling at developmental and Polycomb-associated loci, whereas RAS activation alone produced comparatively fewer epigenetic rearrangement.

These observations support a model in which cellular pliancy is an intrinsic and epigenetically encoded property of specific epithelial cell states that determines their competence to respond to oncogenic stress. Rather than emerging exclusively as a consequence of oncogenic activation, pliancy may reflect regulatory properties established before the oncogenic insult that dictates how epithelial cells interpret and accommodate oncogenic signaling. In this framework, oncogenic signaling may exploit or reveal capacities already encoded within particular cell states rather than creating them, while also inducing further regulatory remodeling. This places the pre-existing epigenetic state, alongside the initiating mutation, at the center of transformation competence.

We propose that competence of this kind is encoded at the level of chromatin organization, which may constrain or facilitate the transcriptional programs available to cells following oncogenic activation. ZEB1, a master regulator of EMT, appears to act here on a broader scale, with oncogenic RAS providing the initiating signal under the backdrop of ZEB1 establishing the epigenome, resulting in preserved responsiveness rather than directed commitment. Developmental regulators remained enriched within poised bivalent domains throughout oncogenic adaptation, maintaining the configuration described by Bernstein and colleagues as enabling rapid lineage-specific activation while preserving transcriptional repression^21,22^. Because epigenetic regulators are themselves subject to this remodeling, becoming both drivers and targets of it, the primed state acquires a second-order regulatory layer of the kind increasingly recognized as stabilizing cell identity and preserving epigenetic memory^23,24^.

These findings align with the broader cell-of-origin literature demonstrating that tumor initiation depends strongly on the cellular context in which oncogenic mutations occur, from the Visvader laboratory’s demonstration that mammary epithelial populations differ in their susceptibility to transformation to work from Blanpain, Batlle and colleagues on developmental context as a determinant of cancer susceptibility^25–27^. They also extend a line of work from our own laboratory. We previously showed that RAS-driven transformation of human mammary epithelial cells requires ZEB1-dependent epithelial-to-mesenchymal plasticity, with ZEB1 induced downstream of RAS through IL-6 and IL-1α secreted by neighbouring senescent cells^19^, establishing both the requirement for ZEB1 and the route by which oncogenic signaling reaches it. The present findings extend this framework by identifying heterogeneity in EMT-associated transcriptional programs within the luminal progenitor compartment of non-transformed mammary epithelium. This raises the possibility that the responsiveness of epithelial cells to oncogene-induced paracrine signaling is influenced by pre-existing cellular and epigenetic properties. Thus, the acquisition of transformation competence may depend not only on the signals received by epithelial cells but also on the regulatory context in which these signals are interpreted. Pliancy is distinct from several concepts with which it overlaps. Although stem-like populations frequently displayed high pliancy, stemness refers to self-renewal and multilineage potential, whereas pliancy refers to competence to accommodate oncogenic stress. EMT represents a transcriptional and phenotypic program, whereas pliancy describes a property of a cellular state that may facilitate, but does not necessarily require, the engagement of EMT-associated programs. It is likewise distinct from plasticity, which we have defined as the capacity of cancer cells to reversibly adopt alternative phenotypic states in response to environmental pressures and selective constraintde^19,28^. Whereas plasticity describes the capacity to undergo phenotypic transitions, pliancy describes the capacity to accommodate a particular perturbation, potentially through the engagement of alternative cellular programs. Plasticity may therefore emerge as a consequence of high pliancy, but a plastic cell is not necessarily pliant, and a pliant cell does not necessarily undergo a state transition. Pliancy is not transformation, but competence for it. We further propose that pliancy is perturbation-dependent, since a cellular state that is permissive to oncogenic RAS signaling may not necessarily be permissive to a different oncogenic lesion. As a property of cellular state rather than a fixed attribute of an individual cell, pliancy may also evolve during differentiation, making the susceptibility of a tissue to oncogenic transformation partly dependent on the distribution of its states at the time at the time a lesion arises.

Our conclusions should be considered within the practical limits of this experimental system. Organoids derived from reduction mammoplasty recapitulate aspects of the mammary epithelial hierarchy but lack the full stroma, immune compartment and architectural complexity of the tissue in vivo. Our analyses therefore primarily address epithelial-intrinsic determinants of oncogenic responsiveness, while retaining the possibility of paracrine interactions within the epithelial compartment. The oncogenic perturbation is similarly defined. RAS was induced uniformly across the culture and followed for ten days, whereas a spontaneous oncogenic mutation arises in a single cell within an otherwise normal field and plays out over far longer. Furthermore, single-cell profiling and pseudotemporal reconstruction provide snapshots and inferred relationships between cellular states rather than direct evidence of lineage transitions or individual cellular fates. In the HME models used for the mechanistic work, ZEB1 is constitutively expressed at levels that install the primed configuration efficiently allowing us to investigate the epigenetic consequences of ZEB1 expression but providing limited information about its endogenous regulation in primary mammary tissue. Bulk DNA methylation and CUT&Tag profiling also cannot fully distinguish cell-intrinsic epigenetic remodeling from changes in epithelial population composition. In addition, the chromatin analyses performed following RAS activation do not establish whether the observed histone modification configurations were already present before oncogenic induction. Finally, although the integrated chromatin, transcriptomic and network analyses identify candidate mechanisms through which ZEB1 may influence cellular pliancy, the functional contribution of individual epigenetic regulators and the existence of self-reinforcing regulatory interactions remain to be established. Together, these experimental approaches provide insight into the immediate, cell-intrinsic epigenetic basis of oncogenic response; while the longer-term tissue-level process by which a tumor actually forms lies outside it and remain to be investigated.

We therefore propose that the cell-of-origin be defined not only in terms of lineage identity but also in terms of its degree of epigenetic preparedness for oncogenic stress. Acquisition of an oncogenic mutation may be insufficient on its own to drive transformation in the absence of a cellular context permissive to the engagement of adaptive programs; the outcome of an oncogenic event depends on whether it occurs within a sufficiently pliant cell state capable of interpreting and adapting to aberrant signaling. Depletion of ZEB1 in primary mammary organoids prior to RAS activation would test this directly in normal tissue. Complementary functional perturbation of candidate epidrivers, together with longitudinal analysis of chromatin states and cellular fate, would further determine whether the identified epigenetic configurations contribute directly to transformation competence. Ultimately, oncogenic activation may not exclusively generate the adaptive cellular capacities de novo but may also exploit and reveal properties already encoded within the epigenetic landscape. Understanding the mechanisms that establish and maintain such permissive cellular states may therefore provide opportunities to intercept tumor initiation before overt malignant transformation occurs.

## DISCLAIMER

Where authors are identified as personnel of the International Agency for Research on Cancer/World Health Organization, the authors alone are responsible for the views expressed in this article and they do not necessarily represent the decisions, policy or views of the International Agency for Research on Cancer/World Health Organization.

## METHODS

### Cell culture

Primary human mammary epithelial cells (HMECs) (Lonza) were immortalized by hTERT, and named HME thereafter ^29^. A retroviral inducible pLNCX2-expression vector containing an inducible activation of H-RAS^V12^ (RAS_ER;_ activation by 4-hydroxytamoxifen) was transduced into HME cells to generate HME-RAS_ER_ cells. Constitutive ZEB1 transduction into HME-derived cells led to HME-RAS_ER_-ZEB1 cells. All of these cells were named HME-derived cells hereafter.

HME-derived cells were cultured in Dulbecco’s Modified Eagle’s Medium (DMEM)/HAMF12 medium with 1 % glutamax (Thermo Fisher Scientific) supplemented with 10% heat-inactivated fetal calf serum (Eurobio Scientific), 100 UI/mL penicillin, 100 µg/mL streptomycin (Thermo Fisher Scientific), 10 ng/ml human epidermal growth factor (EGF) (Peprotech), 0,5 mg/ml hydrocortisone (Sigma Aldrich) and 10 mg/ml insulin (Novorapid®, Novonordisk), at 37°C in 5% CO_2_/95% air. To maintain the expression of RAS and ZEB1 cells were cultured with 100 µg/mL of neomycin (Thermo Fisher Scientific) and 0.5 µg/mL of puromycin (Thermo Fisher Scientific) respectively. To induce RAS activation in HME-derived cells, (Z)-4-Hydroxytamoxifen (4-OHT) (Sigma, #H7904) was added every 2 to 3 days in the medium at 500 nM.

All cell lines were regularly tested negative in the MycoAlert mycoplasma detection kit (Lonza).

### Normal breast tissue dissociation

Mammoplasty samples obtained from women (18 to 55 years old) at the Centre Léon Bérard Hospital (Lyon, France) were used according to approved IRB protocols for research on human subjects. Before the scientific use of samples and data, patients were appropriately informed and provided written consent, in compliance with French and European regulations. Normal breast tissues from reduction mammoplasties were dissociated mechanically and enzymatically. Tissues were minced and dissociated in 1:1 Ham’s F12/Dulbecco’s modified Eagle’s medium DMEM (Thermo Fisher Scientific) supplemented with 1 % glutamax (Thermo Fisher Scientific), 300 U/ml collagenase (Worthington) and 5 mg/ml hyaluronidase (Sigma Aldrich) at 37 °C for 16 h. The epithelial-cell-rich pellet was collected by centrifugation at 1000 rpm for 5 min, then was subjected to one wash with Hank’s Balanced Salt Solution (HBSS) (Thermo Fisher Scientific). The supernatant from the first centrifugation contained the mammary stromal cells (fibroblasts and endothelial cells) was discarded. The cell suspension was filtered through a 40-μm nylon mesh (Clearline) and centrifugated at 1000 rpm for 5 min. To remove red blood cells Red Blood Cell Lysis buffer (Thermo Fisher Scientific) was added to the cells at room temperature for 3 min. HBSS was added to stop the digestion. The epithelial-cell-rich pellet (95–99% purity) was obtained by centrifugation at 1000 rpm for 5 min.

### Organoids

Cell suspension (from reduction mammoplasties or HMEi-derived cells) was resuspended in Reduced Growth Factor Basement Membrane Matrix BME (BioTechne). A 50 µl drop of this BME suspension containing 1000 cells was placed in the center of a well of a prewarmed Ultra-Low-Attachment 96-well plate (Corning), allowed to solidify at 37 °C for 20min. Upon completed gelation, 200µl of organoid medium supplemented with different factors was added to each well (Sachs et al., 2018, Cell): human recombinant epidermal growth factor (50 ng/ml; PetroTech #AF-100-15), human recombinant Noggin (100 ng/ml, conditioned media from 293T-Noggin producing cells, a kind gift from Clevers lab), human recombinant R-spondin 1 (500 ng/ml, conditioned media from 293T-HA-R-spondin producing cells (Cultrex)), n-acetylcysteine (2,5 mM; Sigma-Aldrich #A9165), SB202190 (50nM, Sigma-Aldrich #S7067), Y-27632 (5µM, Abmole #Y-27632), A83-01 (500nM, Tocris #2939), Nicotinamide (10 mM; Sigma-Aldrich #N036), Fibroblast Growth Factor FGF7 (5 ng/ml; PeproTech #AF-100-19), Fibroblast Growth Factor FGF10 (100 ng/ml; PeproTech #AF-100-26), Neuregulin1 (5nM, PeproTech #100-03), B27 supplement (1×; Thermo Fisher Scientific #17504-44), GlutaMAX (1X; Thermo Fisher Scientific #12634-034), Hepes (10 mM; Thermo Fisher Scientific #15630-056), Primocin (50 µg/ml, Invivogen #Ant-pm-1) and penicillin-streptomycin (100 U/ml; 100 μg/ml; Thermo Fisher Scientific #15140-122) in Advanced DMEM/F-12 (Thermo Fisher Scientific #12634-034). Organoids were cultured in humidified 37°C/5% CO2 incubators. Each two weeks, organoids were passaged by mechanic and enzymatic dissociation.

For immunofluorescence labelling of organoids, primary antibodies anti-K8/K18 (clone 5D3, MA5-14088 Invitrogen, dilution 1:250), anti-E-cadherin (clone 36, 610182 BD Bioscience, dilution 1:400), anti-EpCAM (clone VU1D9, 2929S cell signaling, dilution 1:800) and secondary antibodies Goat anti-Rabbit IgG (H+L) Cross-Adsorbed Secondary Antibody, Alexa Fluor 555 (Life technologies A-21428), Goat anti-Rabbit IgG (H+L) Cross-Adsorbed Secondary Antibody, Alexa Fluor 568 (Life technologies A-10042), or Goat anti-Mouse IgG (H+L) Highly Cross-Adsorbed Secondary Antibody, Alexa Fluor 555 (Life technologies A-21424), Goat anti-Mouse IgG (H+L) Highly Cross-Adsorbed Secondary Antibody, Alexa Fluor 568 (Life technologies A-10037), Goat anti-Mouse IgG (H+L) Highly Cross-Adsorbed Secondary Antibody, Alexa Fluor 488 (Life technologies A-21202), Goat anti-Mouse IgG (H+L) Highly Cross-Adsorbed Secondary Antibody, Alexa Fluor 680 (Life technologies A-10038), were used. Actin was marked with phalloidin conjugated FITC (Fluorescein phalloidin) (F432, Invitrogen, dilution 1:100) and nuclei were marked with Hoechst 33342 (H1399, Invitrogen, dilution 1:1000) or DAPI (D1306, Invitrogen, dilution 1:1000). Imaging was performed with Carl Zeiss LSM 880 Confocal Microscope.

### Lentiviral and retroviral infections

To produce H-RAS^V12^_ER_ (RAS_ER_), ZEB1 or control retroviral particles, 2x10^6^ Phoenix cells (ATCC) were transfected by GeneJuice® Transfection Reagent (MerckMillipore) with 10 µg of pLNCX2-RAS_ER_-neo, pLNCX2-neo-empty, pBabe-ZEB1-puro or pBabe-puro-empty. At 48 hours post-transfection, the supernatant was collected, filtered, supplemented with 5 µg/ml of polybrene (Sigma) and combined with targeted cells for 6 hours. Cells were selected 48 hours following the infection with neomycin 100 µg/ml for RAS_ER_ and puromycin 0.5 µg/ml for ZEB1. To induce RAS activation in HME-derived cells, (Z)-4-Hydroxytamoxifen (4-OHT) (Sigma, #H7904) was added every 2 to 3 days in the medium at 500 nM.

H-RAS^V12^_ER_ or control lentiviral particles (pWPIR-RAS_ER_-GFP and pWPIR-GFP-empty) were generated by the lentivectors production facility/SFR BioSciences Lyon (UMS3444/US8) (Gisèle Froment, Didier Nègre and Caroline Costa) according to their transduction protocols. The viruses were titrated by flow cytometry. Organoids were dissociated mechanically and enzymatically. Dissociated organoids were transduced with viruses at MOI= 5,5.10^6^ pfu/ml. supplemented with 5 µg/ml of polybrene during 3 hours in Ultra-Low Attachment 96-well plate. After 3 hours, viruses were removed, organoids were centrifuged and incubated in new ULA 96 plate with complete organoid medium. To induce RAS activation in organoids, (Z)-4-Hydroxytamoxifen (4-OHT) was added in the medium at 500nM after 2 months of culture.

### Plasmids

The retroviral plasmids: pLNCX2-RAS-ER-neo (#67844) and pLNCX2 neo-empty ^30^ were purchased from Addgene. pBabe-ZEB1-puro was kindly provided by Pr. E. Tulchinsky (Nazarbayev University School of Medicine, Kazakhstan) and pBabe-puro-empty was kindly provided by Dr M. Tommasino. The pCMVdeltaR8.91, phCMVG-VSVG and pWPIR-GFP-empty vectors are gifts of Didier Nègre (International Center for Infectiology Research, Inserm U1111 - CNRS UMR5308 - ENS de Lyon - UCB Lyon1, EVIR Team, Lyon, France).

The bicistronic vector pWPIR-GFP-empty was modified from the pWPI vector (Trono lab, Ecole Polytechnique Fédérale de Lausanne) by replacing the E1Fα promoter by a short E1Fα promoter and by altering the multiple cloning site. The full-length human H-RAS^V12^-ER cDNAs from pLNCX2-RAS_ER_-neo vector was cloned into the pWPIR-GFP-empty to obtain pWPIR-RAS_ER_-IRES-GFP construct. pWPIR-RAS_ER_-GFP allow, for co-expression of RAS_ER_ and GFP, under the control of the short E1Fα promoter.

### Reagents

To induce RAS activation in HME-derived cells, (Z)-4-Hydroxytamoxifen (4-OHT) (Sigma, #H7904) was added every 2 to 3 days in the medium at 500 nM.

### Flow cytometry sorting

Flow cytometry sorting of normal breast tissue was performed as previously described using the same gating strategy^14^. Briefly, after dissociation resultant populations were flow-sorted using anti-CD326 (EpCAM)-APC (dilution 1:400, clone REA764, Miltenyi #130-111-000), anti-CD10 labeled PE-Cy7 (dilution 1:10, clone HI10a, BD Biosciences # 565282) and biotin anti-CD49f (dilution 1:10, clone eBioGoH3, eBioscience #48-0495-82) coupled with a Streptavidin eFluor® 450 (dilution 1:10, eBioscience #48-4317-82), and with the following lineage markers: CD31 (dilution 1:50, clone WM59, BD Biosciences #555446), CD140b (dilution 1:50, clone 28D4, BD Biosciences #558821), CD45 (dilution 1:25, clone HI30, eBioscience #12-0459-42), all labeled with PE. Following incubation with the antibodies described above cells were analyzed for ALDH1 activity using ALDEFLUOR assay (Stemcell Technologies #01700), following the manufacturer recommendations. For viability assays, cells were stained with the Fixable Viability Dye eFluor® 780 (dilution 1:500, eBioscience, #65-0865-14) for 15 min. Cell sorting was performed using a FACS ARIA III instrument (BD Biosciences).

### RNAseq

For RNAseq, RNA was extracted using RNeasy Mini Kit (Qiagen {#74106) according to manufacturer’s instructions, from HME, HME-RAS3, HME-RAS10D, HME-ZEB1, HME-ZEB1-RAS3D, HME-ZEB1-RAS10D cells. Total RNA concentration and purity were determined from 260 and 280 nm absorbance using ND-1000 NanoDrop spectrophotometer. RNA sample quality control analysis was realized by Agilent RNA ScreenTape assay (Agilent #5067-5576) following the manufacturer’s instructions. 1µg of RNA was used for the sequencing. RNA libraries were prepared with the TrueSeq poly-A+ kit from Illumina and sequenced on the genomic platform of the CRCL, on an Illumina NovaSeq 6000 sequencing machine with a paired-end protocol (2x75bp, 32Mp reads).

### CUT&Tag

CUT&Tag assay was carried out using CUT&Tag-IT Assay Kit (Active motif, 53160) following manufacturer’s protocol. Briefly, 1,5x10^5^ cells were harvested using Accutase cell detachment solution (Stem Cell Technologies, 07920). After binding with Concanavalin A beads, cells were incubated with primary antibody targeting H3K27me3 (Active motif, 39156), or H3K4me3 (Active motif, 39060) overnight at 4C. Samples were then incubated with Guinea Pig anti-Rabbit antibody, followed by CUT&Tag-IT Assembled pA-Tn5 Transposomes. After incubation with tagmentation buffer at 37C for 1 hour, released DNA was extracted by DNA purification column for library preparation and SPRI Beads clean-up. Paired-end sequencing was performed with NovaSeq6000 (SP 100 cycle kit, 2x38bp 10M reads) at the genomic platform of the CRCL.

### Single Cell Multiome ATAC + Gene Expression

The single cell ATAC and gene expression (GEX) profiles were generated using the 10x Genomics Chromium Next GEM Single Cell Multiome ATAC + GEX assay kit following the manufacturer’s instructions (CG000338, Rev. A, 10X Genomics). Briefly, nuclei were isolated from 3x10^5^ cells from organoids transfected with RasER-GFP at 3 days and 10 days following induction of RAS, emptyVector-GFP and non-transfected organoids, and from 15 mg of frozen mammoplasty samples using the Chromium Nuclei Isolation protocol (CG000505, Rev A, 10X Genomics) and resuspended in 1x Diluted Nuclei buffer containing RNase inhibitors and DTT 1mM. Nuclei were counted with a manual hemocytometer and used at a final concentration of 2500–5000 nuclei per μL to achieve 7000 targeted nuclei recovery per sample. Generated libraries were pooled and sequenced on NovaSeq 6000 using S2 sequencing kit (100 cycles, Illumina) at the genomic platform of the CRCL.

### EPIC methylation array

For methylome assay, DNA was prepared using QIAamp DNA Mini Kit (Qiagen # 51306) according to manufacturer’s instructions, from HME, HME-RAS3, HME-RAS10D, HME-ZEB1, HME-ZEB1-RAS3D, HME-ZEB1-RAS10D cells. Total DNA concentration and purity were determined from 260 and 280 nm absorbance using ND-1000 NanoDrop spectrophotometer. DNA Sample Quality Control Analysis was realized by Agilent DNA ScreenTape assay (Agilent #5067-5365) following the manufacturer’s instructions. 1µg of DNA was used for the sequencing. Global methylation profiles were generated using Infinium Methylation EPIC array 850K (Diagenode #G02090000).

### Statistical analysis

For all biological experiments, significance testing was performed using Prism Software version 7.0 (GraphPad). P values are calculated by 1-way ANOVA and Tukey multiple comparison test as specified in the figure legends. All experiments were repeated at least three times, unless stated otherwise. Kinetics analysis data are plotted as median +/-range and all points were shown. P-values <0.05 were considered to be significant.

### Bioinformatics analysis

#### Statistical analyses

All analyses and statistical tests were carried out with the R software (v4.1.0) ^31^ and plots were generated with *ggplot2* (v3.4.3) ^32^. All statistical tests were two-tailed and p-values were corrected, when indicated, with the Benjamini-Hochberg method ^33^. Enrichment of genelists in specific biological pathways were tested using *clusterProfiler* (v4.2.2) and *msgidbr* (v7.5.1) R packages ^34,35^. Pathway lists originated from MSigDB (Molecular Signatures Database) Hallmark (H) and Gene Ontology (C5) gene sets ^36^.

#### RNA-Seq processing and analysis

For careful quality controls, raw data were aligned on the human genome (GRCh38) with STAR (v2.7.8a) ^37^, with the annotation of known genes from gencode v37. RNA quality control metrics were computed using RSeQC (v4.0.0) ^38^. Gene expression was quantified with Salmon (1.4.0) ^39^ on the raw sequencing reads, using the annotation of protein coding genes from gencode v37 as index.

Starting from normalized expression values (log2TPM), an unsupervised hierarchical was completed using the top 10% most variant genes as input data, with Euclidean distance metric and Ward.D clustering algorithm. Differential expression analyses were performed through the R package *DESeq2* (v1.34.0) ^40^, using Wald test, batches effect correction for replicates and *apeglm* shrinkage estimator (v1.14.0) ^41^. Single sample GSEA (ssGSEA) scores were computed on TPM data through *gsva* R package ^42^. Heatmaps were generated with the R package *ComplexeHeatmap* (v2.10.0) ^43^. Additional gene set enrichment was performed with ToppGene Suite https://toppgene.cchmc.org/ ^44^.

#### CUT&Tag processing and analysis

Raw sequencing data were processed with nf-core/cutandrun pipeline v.3.1 (https://nf-co.re/cutandrun/3.1) ^45^. Briefly, after adapter trimming using Trimgalore, Fastq files were aligned with Bowtie2 to the human reference genome GRCh38. Reads were filtered on quality and mapping, as well as for blacklisted regions ^46^ followed by duplicate marking. BigWig files were generated and peak calling was conducted using SEACR in stringent mode (https://github.com/FredHutch/SEACR) ^47^ independently on each replicate, without using control data as recommended by the manufacturer (Active Motif ®).

Differential peak calling analysis and heatmaps were performed using *DiffBind* R package. For each comparison, on one hand, peaks were considered as “specific” to a condition if they were called in both replicates of a condition but neither of the other. In addition, peaks significantly found as differentially bound by DiffBind R package were joined to each specific peaks list. On the other hand, peaks were considered as “common” if they were called in both replicates of both condition and were not significantly differentially bound in either of them.

Genomic localization of called peaks was performed through *assignChromosomeRegion* function from *ChIPpeakAnno* R package (v3.28.1) ^48,49^. Distance to closest TSS was defined using *annotatePeakInBatch* function with the output set as "*nearestLocation*”. Finally, peak-to-gene assignment was conducted through the *annotatePeakInBatch* function using the following options: output="overlapping", bindingRegion=c(-1000, 500), FeatureLocForDistance="TSS", select="all". Annotation data were obtained from *TxDb.Hsapiens.UCSC.hg38.knownGene* (v3.14.0) (Team BC et al, 2019) using "transcript" as feature. The list of recurrently mutated epigenetic regulator driver genes (“epigenetic regulators”) were described in ^50^.

Data visualization of H3K4me3 and H3K27me3 binding patterns was performed with Integrative Genomics Viewer (IGV) tool (Version 2.12.2 07/14/2023). Networks analyses of pliancy-specific epigenetic regulators were constructed with the GeneMANIA package (https://genemania.org/) (Warde-Farley et al., 2010). Venn diagrams for comparing gene lists were generated with Venny 2.1 tool Oliveros, J.C. (2007-2015) https://bioinfogp.cnb.csic.es/tools/venny/index.html. Gene set enrichment was performed with Enrichr tool https://maayanlab.cloud/Enrichr/ (Chen et al., 2013)

#### Methylation EPIC array data processing and analysis

All analyses were conducted in the R statistical software (v4.1.2)^31^. Raw IDAT files for each sample were processed using the Bioconductor package “SeSAMe” (version sesame_1.20.0) for extraction of probe signal intensity values, normalization of probe signal intensity values, and calculation of β-values from the normalized probe signal intensity values^51–53^. The β-value is the measure of DNA methylation for each individual CpG probe, where a minimum value of 0 indicates a fully unmethylated CpG and a maximum value of 1 indicates a fully methylated CpG in the population. CpG probes with a detection p-value > 0.05 in any one sample were excluded from the analysis.

Differentially methylated CpGs were called using limma contrast matrix (version limma_3.58.1), and were considered significant with log2FC = 1 and pval <= 0.001. Heatmaps of differentially methylated CpGs were generated using pheatmap (version pheatmap_1.0.12) using the average of the three biological replicates of each sample group. Enrichment analysis of differentially methylated CpGs was conducted using the KYCG_plotEnrichAll() function within SeSAMe.

### Single Cell Multiome ATAC + Gene Expression

#### Data Acquisition and Preprocessing

We employed CellRanger-ARC (v 2.0.0) count function for preprocessing scRNAseq and scATACseq data, aligning it to the reference genome refdata-cellranger-arc-GRCh38-2020-A-2.0.0.

#### Data Analysis

The dataset was stratified into three subsets: mammary sample only, organoid control sample only, and RAS-induced samples at 72 hours and 10 days, with organoid control samples merged. For data analysis, we utilized Seurat (v4.3.0) and Signac (v1.7.0). Initial preprocessing involved removing mitochondrial, ribosomal genes, and MALAT1. Quality control steps filtered out cells exceeding 15% expressed mitochondrial genes, over 10,000 expressed genes, or with total fragments in peaks less than 3,000 or more than 20,000. Further criteria included less than 15% ATAC reads in peaks, a genomic blacklist ratio exceeding 0.05, nucleosome signal greater than 2, and TSS enrichment less than 2. To analyze RAS-induced samples with organoids, we adjusted cutoffs, allowing a limit of 25% for expressed mitochondrial genes, without constraints on expressed genes per cell, and a TSS enrichment threshold greater than 1.5. We employed scDblFinder (v1.8.0) for doublet identification, marking but not removing doublets. SingleR (1.8.1) was used for cell type identification.

#### First Dimension Reduction and Clustering on scRNAseq Data

We applied normalization with LogNormalize and a scale factor of 10000, identified the 1000 most variably expressed genes using the vst method, and performed data scaling and PCA. For the analysis merging RAS-induced samples, batch effect removal was carried out using the FindIntegrationAnchors function and corrected PCA with the IntegrateEmbeddings function. Subsequently, the most important axes of the PCA were selected (30 for normal mammary tissue and RAS induced samples, 40 for organoid), and UMAP dimension reduction, followed by clustering using the Leiden algorithm, was performed. The best resolution was chosen for each dataset (0.8 for normal mammary sample, 1 for organoid control, and 0.5 for RAS induced samples merged).

#### Combined Dimension Reduction with scRNAseq and scATACseq

scATAC assays underwent processing, involving the identification of top features, normalization with TF-IDF, and dimension reduction using the SVD method. Integrated dimension reduction was achieved using the FindMultiModalNeighbors function of Seurat, incorporating PCA and LSI reductions from RNA and ATAC assays, respectively. An integrated UMAP was created using this multimodal graph, and cell clusters found using the RNA assay were projected. Marker genes and peaks were identified using the FindAllMarkers function. Enriched pathways per cluster were determined using the getEnrichedPathways function of the cerebroApp R package, leveraging Gene Ontology databases. Lastly, specific signature scores per cells were computed using the UCell package (v1.1.1). Additional gene set enrichment was performed with ToppGene Suite https://toppgene.cchmc.org/ ^44^

## Reporting summary

Further information on research design is available in the Nature Portfolio Reporting Summary linked to this article.

## Code availability

No new code or algorithms were developed for this paper. All analyses were performed using previously published, publicly available software packages, as described in the Methods, with parameters specified therein.

## Acknowledgements

We would like to thank the following platforms of the CRCL: the Biological Sample Management Platform (PGEB, Lyon, France) for providing the human biological samples, the cancer genomics platform (CGP) for all the multiomics, Cut&TAG and RNAseq sequencing, “Gilles Thomas” bioinformatics platform (Gilles Thomas Paltform) for all the bioinformatic analyses, the flow cytometry core facility (CYLE) and the cell imaging platform (PIC) for the flow cytometry and immunofluorescence staining.

## Author contributions

R.B. designed most of the experiments, analyzed the data and interpreted results. C.L., and F.F. contributed to experiments setup, methodology optimization, validation, and resources. R.M.P., R.L.T., A.F., and L.T performed the bioinformatic analysis. V.J, R.K., F.A., H.d.B. contributed to cell culture experiments and generated the cell lines. T.W., B.G., A.Y.S, A.P.M. contributed to discussions about the project and exchanged ideas about the manuscript review and editing; R.B. and M.O. drafted the original manuscript, with input from all the other authors. A.P. and M.O. conceived the study, managed and oversaw the overall project. The final manuscript was edited and approved by all authors.

---

**Extended Data Figure 1:**
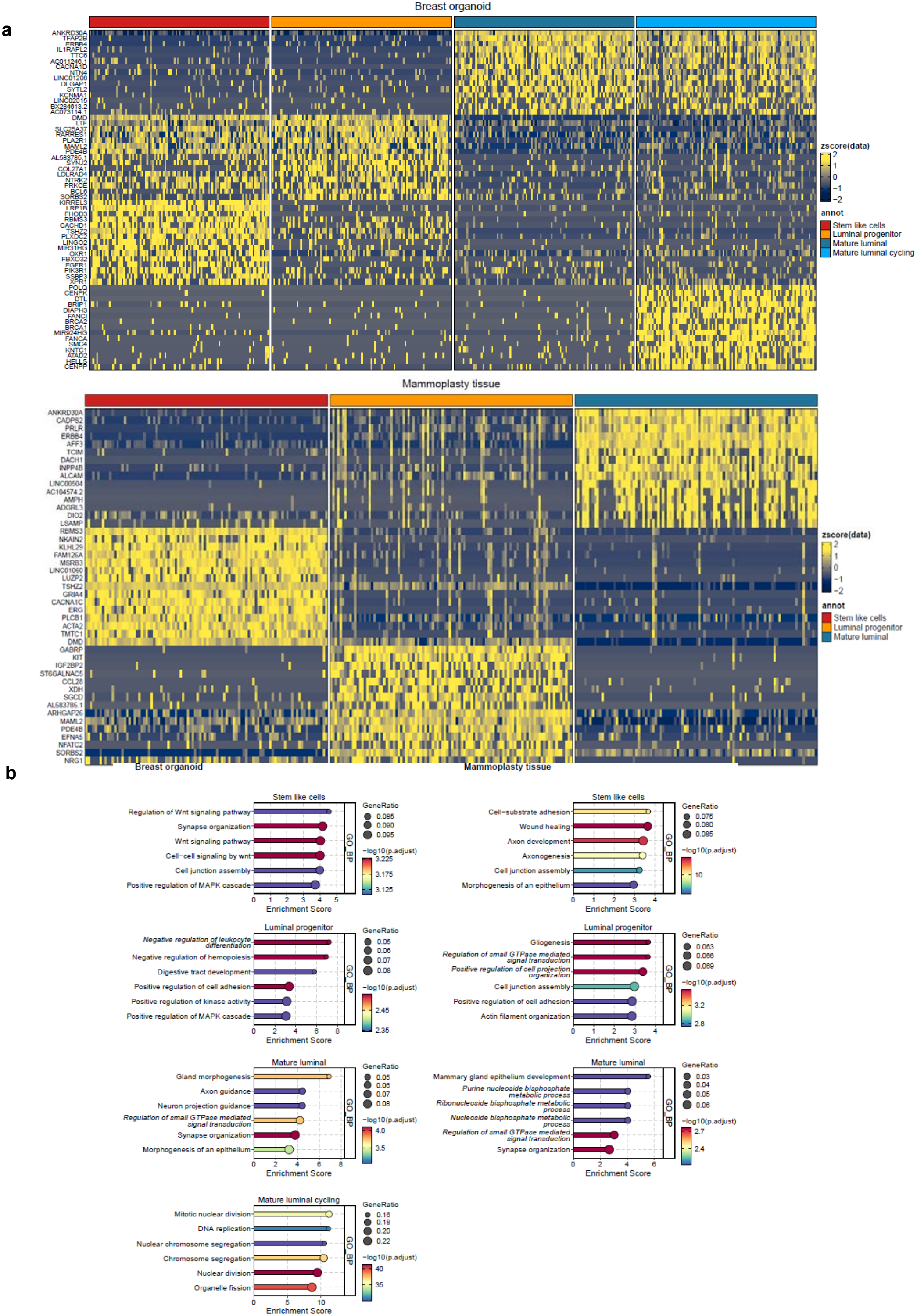
Transcriptional signatures and pathway enrichments reveal conserved cellular programs in mammoplasty tissue and derived organoids. **(a):** Heatmap of the gene expression of the top 15 marker genes per cell population for the organoid untreated sample **(top)** and the mammoplasty on **(bottom). (b):** Enriched pathways from the Gene Ontology Biological pathways database identified using marker genes from each cell population in the untreated organoid sample (left) and the mammoplasty sample (right).

**Extended Data Figure 2:**
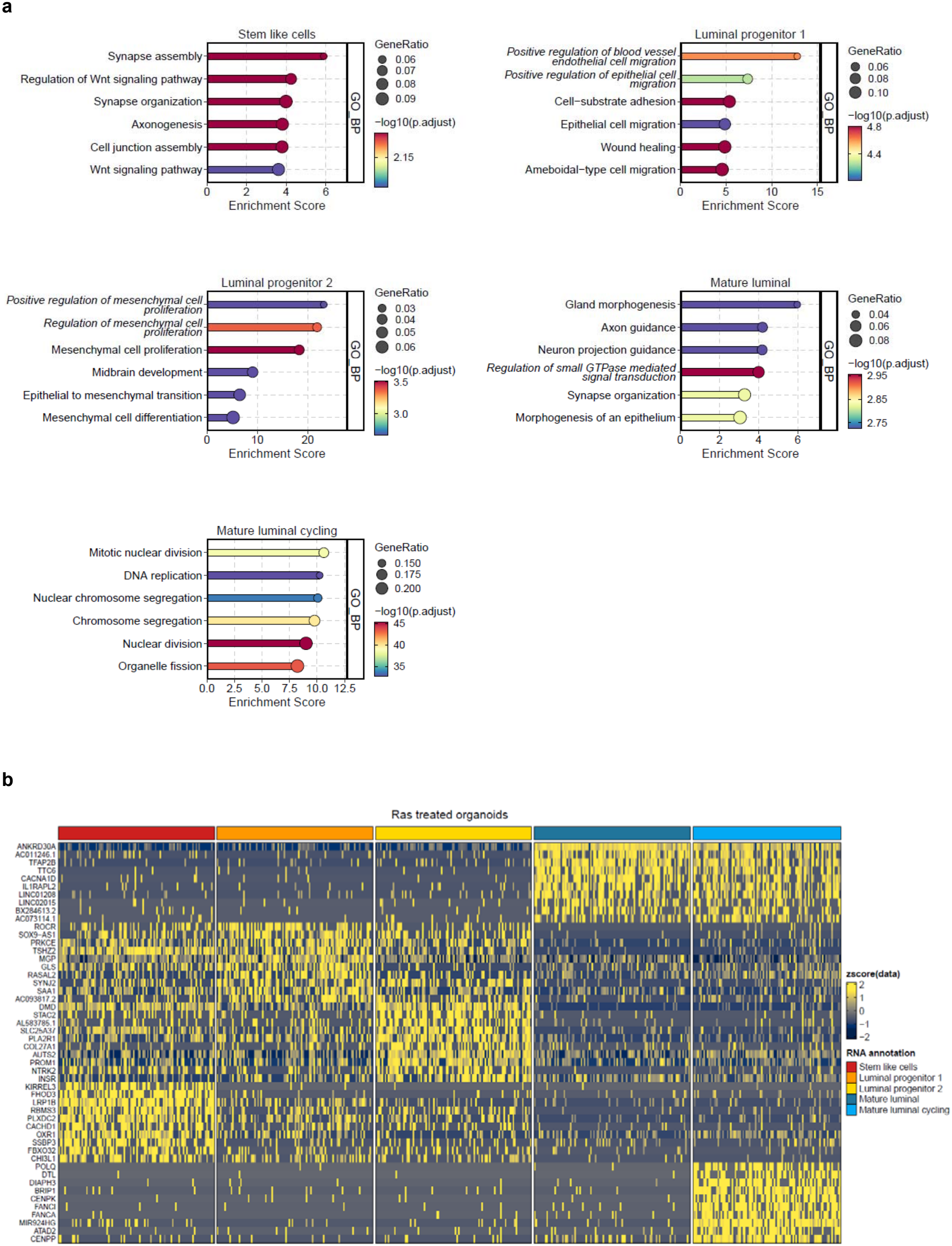
Integrated organoid profiling reveals distinct marker-gene programs and enriched biological pathways after RAS activation. **(a):** Heatmap of the gene expression of the top-10 marker genes per cell population for the organoid integrated dataset. **(b):** Enriched pathways from the Gene Ontology Biological pathways database identified using marker genes from each cell population in the integrated organoid dataset.

**Extended Data Figure 3:**
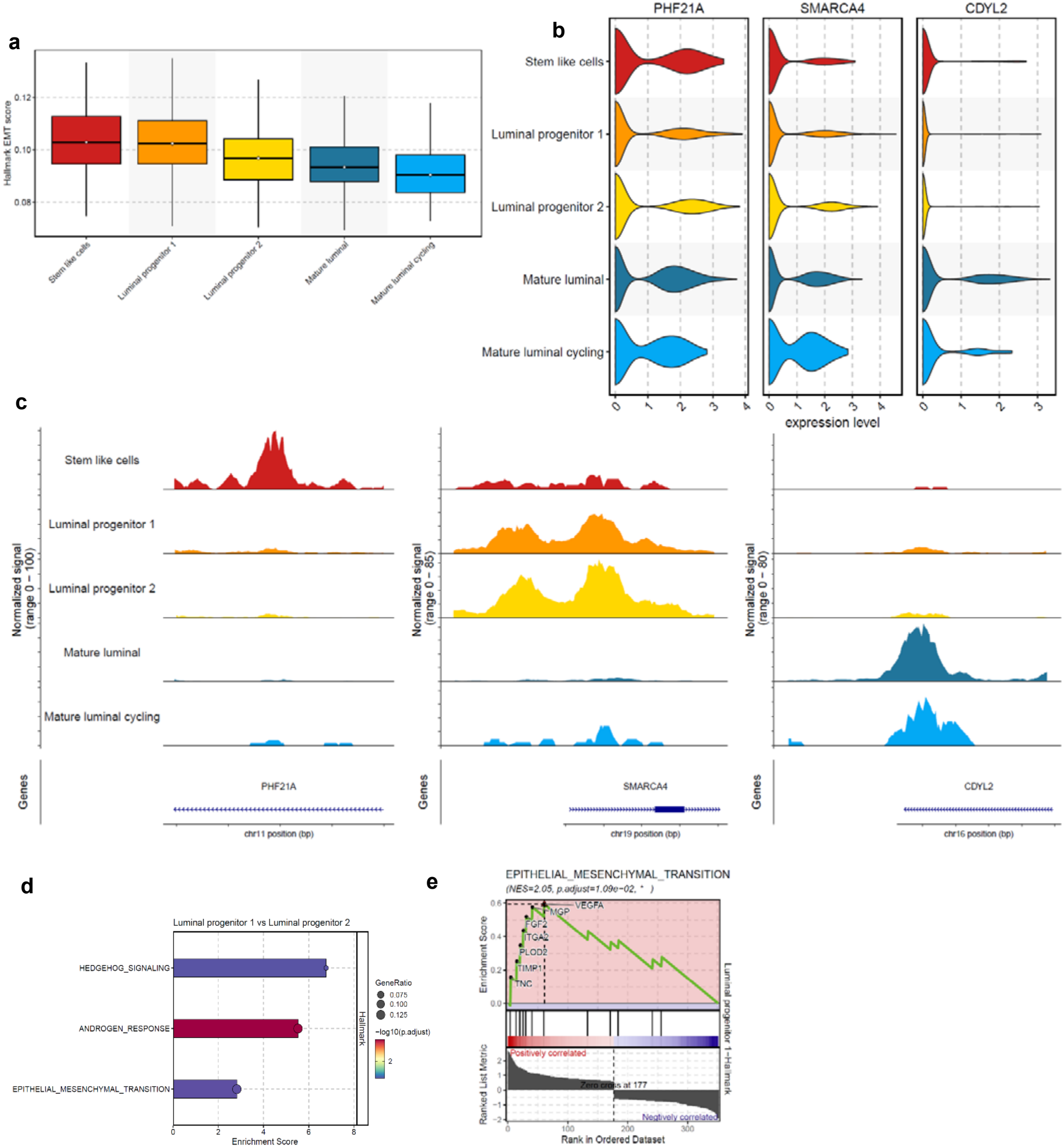
EMT gene signatures and epigenetic regulators distinguish luminal progenitor subpopulations in RAS-induced organoids. **(a):** Boxplots of the hallmark epithelial mesenchymal transition gene signature from MSigDB scores in each gene expression clusters, illustrating the stemness difference between luminal progenitor 1 and 2. **(b):** GSEA plot of the hallmark epithelial mesenchymal transition gene signature from MSigDB. Genes were pre-ranked based on their differential expression between luminal progenitor A and B. **(c):** Enriched pathways from the Hallmark MSigDB database identified using differentially expressed genes between luminal progenitor A and B. **(d-e):** Representative genes illustrating cell population–specific features (PHF21A, SMARCA4, CDYL2). Panels show gene expression **(e)** and chromatin accessibility **(d)** for the three marker genes in the integrated RAS-induced organoid samples, highlighting their specificity in the studied cell populations. Genes were selected by crossing the marker peaks of each cell population with a list of genes known to be involved in epigenetic modifications.

**Extended Data Figure 4.**
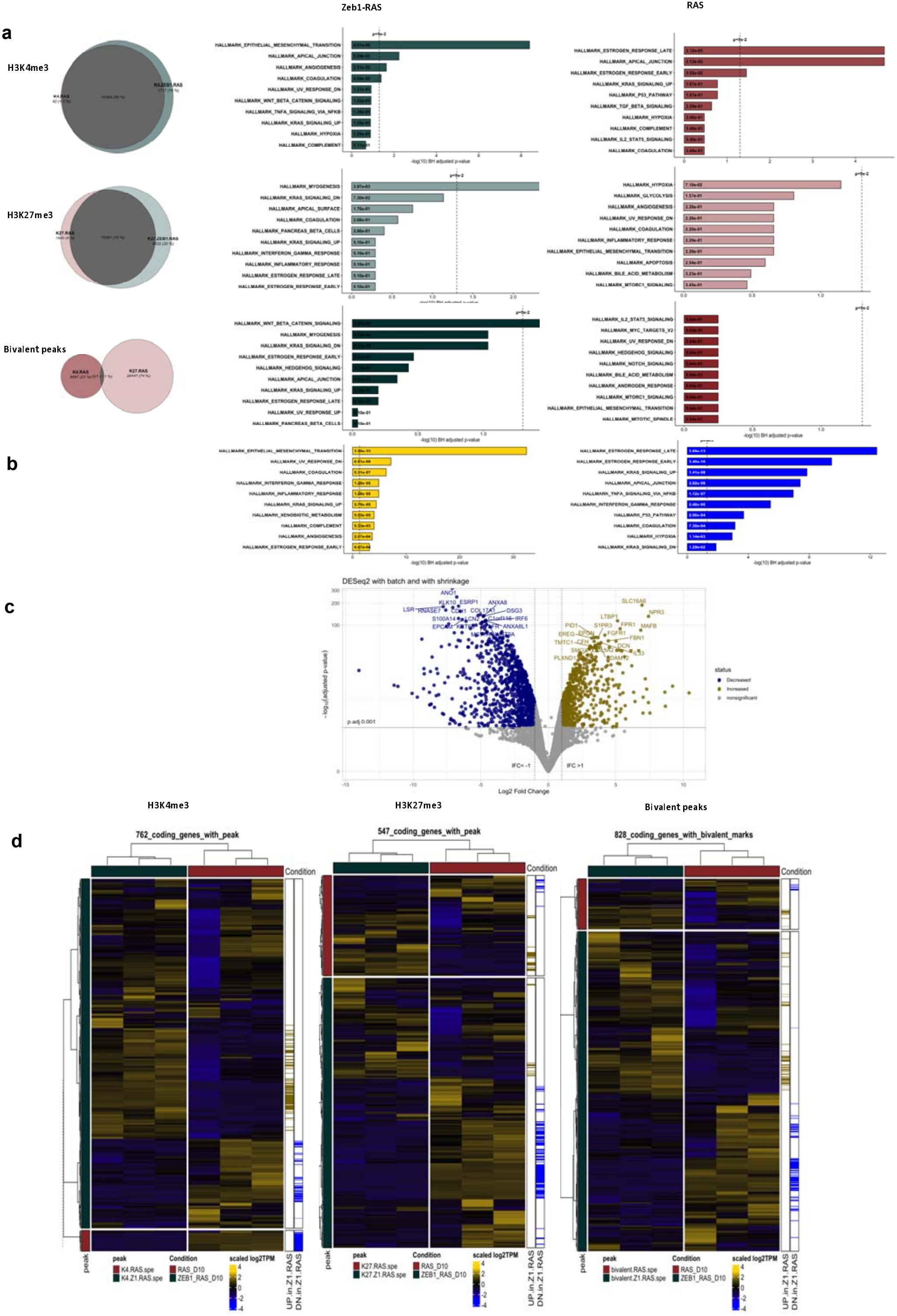
Integrative transcriptomic and CUT&Tag analysis reveals H3K4me3 and H3K27me3-dependent regulation in the context of ZEB1 at day 10 post-induction of RAS. **(a**) Venn diagram (left) and pathway enrichment analysis (right) of Hallmark genes with H34Kme3 (upper panel), H3K27me3 (middle panel) or common H3K4me3 and H3K27me3 bivalent peaks (lower panel) associated with gene promoters, between ZEB1-RAS (green) or RAS (red) expressing cells. **(b-c)** Differential expression analysis between ZEB1-RAS and RAS cells. Volcano plot **(b)** and pathway enrichment analysis **(c)** for differentially upregulated (yellow) and downregulated genes (blue) in ZEB1-RAS cells compared to RAS cells. **(d)** Heatmaps integrating expression of genes and the presence of specific H3K4me3 (left), H3K27me3 (center) and bivalent (right) peaks in ZEB1-RAS and RAS cells.

**Extended Data Figure 5.**
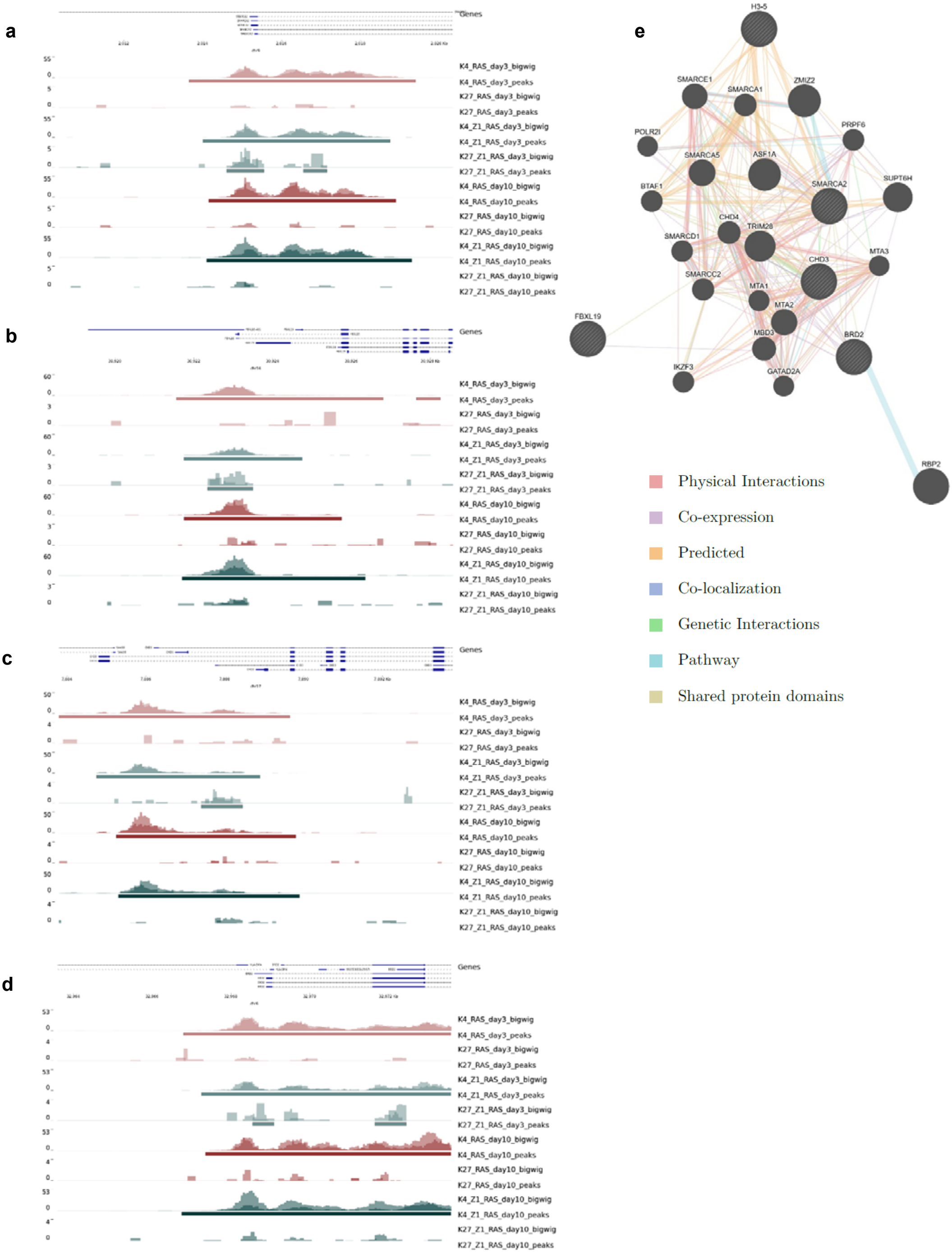
Epigenetic regulator genes and networks associated with H3K4me3 and H3K27me3 marks. **(a-d)** H3K27me3 and H3K4me3 peaks distribution profiles at BRD2 **(a),** SMARCA2 **(b),** CHD3 **(c),** and FBXL19 **(d)** promoters. **(e)** Network analysis of top upregulated epigenetic regulators presenting a differential expression between ZEB1-RAS and RAS cells. Analysis was performed with the GeneMANIA package.

